# Human vaginal epithelial organoids for biotherapeutic development against uropathogens

**DOI:** 10.64898/2026.12.03.771057

**Authors:** Samantha Ottinger, Clare M. Robertson, Alejandra Rivera Tostado, Amal Kambal, Addison B. Larson, Jacob J. Zulk, Holly Branthoover, Mariana Lozano-Cavazos, Camille Serchejian, Zainab A. Hameed, Bishnu Joshi, Lindsey A. Gonzalez, Issac Chaudry, Soneli Gunawardana, Jacques Ravel, Robert A. Britton, Sarah E. Blutt, Kathryn A. Patras

**Author notes:** Corresponding author: Kathryn Patras, One Baylor Plaza, Houston, TX, 77030. Current address: Institute of Microbiology, Faculty of Biological Sciences, Friedrich Schiller University, Jena 07743, Germany (Jacob J. Zulk).

## Abstract

Microbes play both beneficial and pathogenic roles at the vaginal mucosa. Lack of health-associated *Lactobacillus* species can permit colonization by pathobionts such as uropathogenic *E. coli* (UPEC), the leading cause of urinary tract infections. Despite the promise of *Lactobacillus*-containing products for preventing pathogen vaginal colonization, variable clinical efficacy suggests that key protective features may be missing. Here, we developed human vaginal and cervical epithelial organoids from non-invasive sampling from the same donors. We further used vaginal epithelial organoids as a platform to identify vaginal *Lactobacillus* strains or consortia that protect against pathogen colonization. By integrating organoids with *in vitro* microbial community models, we identified individual strains that inhibited UPEC through both direct antimicrobial activity and host-mediated mechanisms. Combining these active strains into defined microbial communities further enhanced anti-pathogen activity in vaginal organoids but not in a murine model. Together, these findings illustrate how human organoid and microbial community methodologies can be leveraged to design vaginal live biotherapeutics with potential for higher potency to displace uropathogens from the human vaginal mucosa.

## MAIN

Urinary tract infections (UTIs) are among the most common bacterial infections with over 400 million annual cases globally^1^. The vast majority of UTIs are caused by uropathogenic *E. coli* (UPEC)^2^. Antibiotics remain the mainstay of UTI treatment, accounting for ∼15% of all US antibiotic prescriptions^3^, yet their efficacy is increasingly threatened by rising prevalence of multidrug-resistant pathogens^4^. Given the high recurrence rate of 20-40% within 6 months^5^, there is urgent need for alternative strategies to treat and prevent UTIs.

UTI is a sexually dimorphic disease, with up to 80% of cases occurring in women^1,2^. The proximity of the urethral opening to the relatively high vaginal microbial biomass is thought to contribute to this increased susceptibility^2^. Uropathogens are detected in the vagina more frequently in individuals with a history of UTI^6–9^. Moreover, vaginal *E. coli* strains can be genetically matched to those isolated from the urinary tract of the same individual^10,11^, supporting UPEC vaginal reservoirs as a source for recurrent infection. Microbial ecological dynamics within the vaginal niche likely influence uropathogen persistence; vaginal dysbiosis, antibiotic exposure, and deplete *Lactobacillus* are shared risk factors for UTI and vaginal uropathogen colonization^7,12–16^.

Clinical studies evaluating *Lactobacillus*-containing interventions have shown mixed effects on UTI recurrence^17–24^, despite promising preclinical data^25,26^. Both microbe-microbe dynamics and host immune factors may contribute to vaginal *Lactobacillus* predominance and these same elements are predictive of early live biotherapeutic engraftment^27–31^. Despite this, existing models of host-microbe interactions at the vaginal epithelium have limited capacity to capture this complexity. Exploration of vaginal microbial dynamics has largely been restricted to computational predictions using clinical samples or assembly of defined strains in bacteriological media under static (batch culture) conditions^29,30,32–35^. *In vitro* modeling of the human vaginal epithelium has primarily used immortalized cell lines^32^; however, primary cells with limited culture duration^32,36^, organ-on-a-chip^37^, and organoid models^38–40^ have been developed, all of which require surgically-sourced tissue specimens.

Here, we present a novel pipeline for evaluating vaginal live biotherapeutic candidates to prevent uropathogen colonization. Using a noninvasive sampling approach, we generated human vaginal epithelial organoids (VEOs) that recapitulate multiple features of the human vaginal epithelium and exhibit distinct transcriptional responses to common vaginal microbes. We then adapted continuous flow minibioreactor arrays (MBRAs)^41^ to measure longitudinal vaginal community dynamics in a physiologically relevant nutritional environment. Using these complementary platforms, we identified vaginal *Lactobacillus* isolates with anti-UPEC and host immunomodulatory properties. Guided by phenotypic profiles, we assembled defined multispecies microbial consortia from selected isolates that provided superior protection against UPEC colonization compared with naturally derived vaginal communities.

### Generation of vaginal and cervical organoids

To establish epithelial organoids from non-transformed epithelial stem cells^42^, healthy, reproductive age donors self-collected vaginal brushings during menstruation (**Figure 1a, Supplemental Table 1**). Samples collected at other stages of the menstrual cycle failed to produce proliferative stem cell populations, perhaps due to increased thickness of the epithelial layer^43^. Brushings dissociated and embedded in Matrigel with vaginal epithelial organoid (VEO) proliferation media formed stratified three-dimensional spheroids (**Figure 1b**), whereas those propagated in cervical epithelial organoid (CEO) proliferation media formed cystic three-dimensional spheroids (**Figure 1c**). Organoid lines were cryopreserved at this stage and maintained proliferative capacity in subsequent thawing and passaging. When differentiated at an air-liquid interface on transwells, VEOs formed a stratified squamous epithelial layer of 5-10 cells thick with evidence of anucleation on the apical surface by H&E staining (**Figure 1b**), and upregulated expression of glycogen metabolism, immune regulation, and cross-linking to extracellular matrix proteins during differentiation (**Figure S1a**). CEOs, on the other hand, formed thinner 3-5 cell thick layers (**Figure 1c**). CEOs exhibited intracellular mucin as measured by Periodic Acid-Schiff staining (**Figure 1c)** whereas VEOs were devoid of mucins (**Figure 1b**). Transcriptionally, proliferating VEOs differentially upregulated pathways related to differentiation (keratinization, formation of the cornified envelope) and immune signaling (antimicrobial peptides, signaling by interleukins, neutrophil degranulation), whereas CEOs upregulated pathways related to mRNA processing and GPCR signaling (**Figure 1d**). Together, these data demonstrate functionally distinct organoids representing the lower female reproductive tract can be generated from non-invasive sampling and continuously proliferated by maintaining stem cell progenitors.

**Figure 1.**
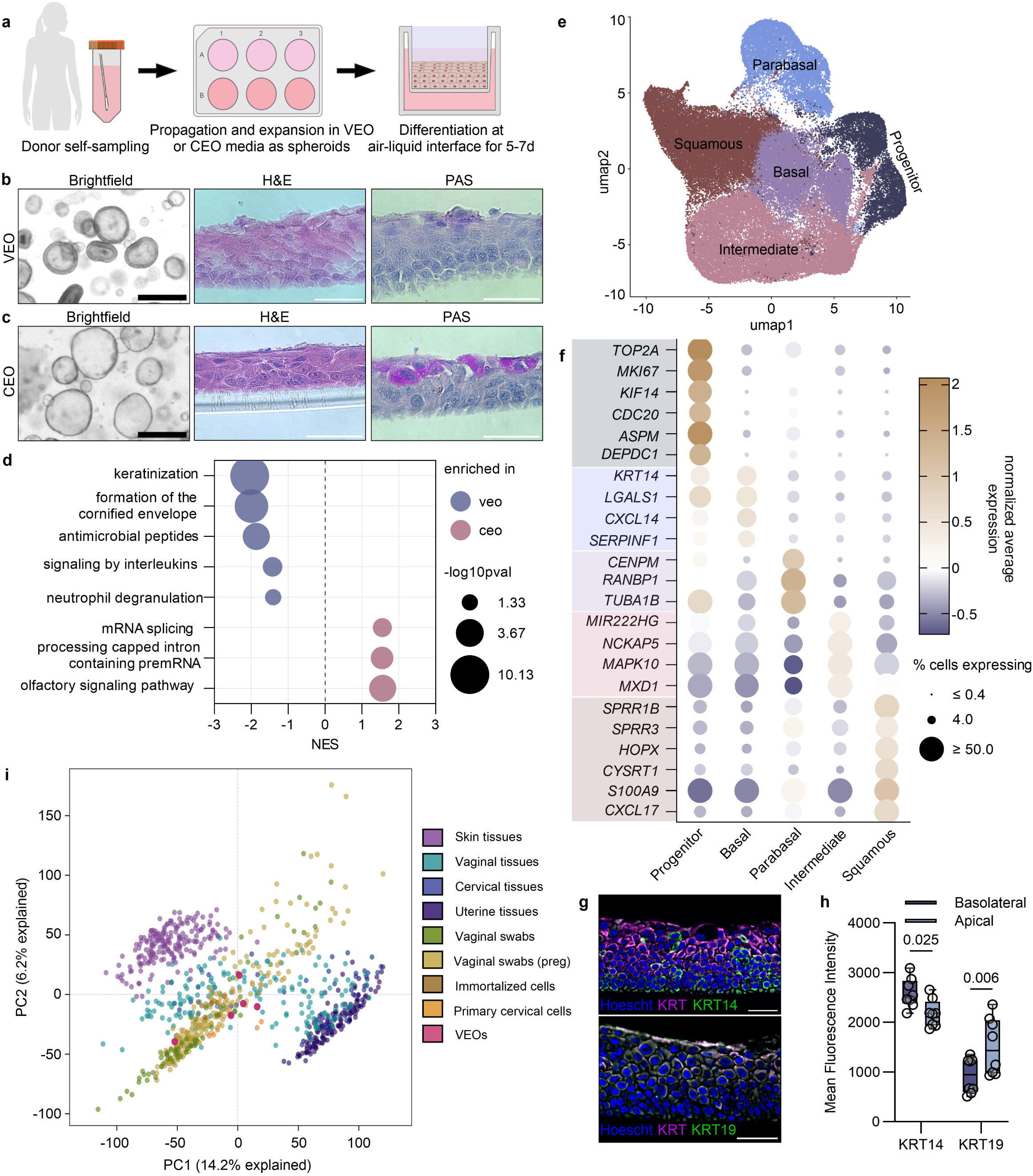
Generation of vaginal and cervical organoids from healthy women using non-invasive sampling. (**a**) Experimental design schematic showing self-collected vaginal brushings were dissociated and embedded in Matrigel, then differentiated using either VEO or CEO protocols, propagated, then plated in transwells. (**b**) From left to right, VEO donor 807 brightfield microscopy of spheroids and hematoxylin and eosin (H&E) staining and Period Acid-Schiff (PAS) staining of transwells. (**c**) From left to right, CEO donor 801 brightfield microscopy of spheroids, H&E, and PAS staining of transwells. (**d**) Select significant Reactome pathway analysis of proliferating 3-dimensional (3D) VEOs (donors 802, 803, 806) and CEOs (donors 803 and 807). (**e**) UMAP projection depicting five keratinocyte populations identified in VEO donor 802 single cell RNA sequencing. (**f**) Select differentially expressed genes defining cell clusters in VEO donor 802 single cell transcriptomics. (**g**) IF microscopy of VEO donor 802 depicting nuclei (blue), KRT14 (top, green), KRT19 (bottom, green) and pan-KRT (magenta). (**h**) Quantification of KRT14 and KRT19 immunofluorescence in the basolateral and apical segments of VEO donor 802. (**i**) Principal coordinate analysis comparing bulk transcriptional profiles of VEOs (donors 802, 803, 806, 807), vaginal swabs collected from MOMENTUM and GRACE cohorts, primary cervical cells cultured *ex vivo*, and GTEx reference tissues for uterus, cervix, vagina, and skin. Box and whisker plots show median, all points, and extend from 25th to 75th percentiles. Scale bars represent 400µm in brightfield spheroid images, 40µm in all other images. *n=*2-3 (d), *n=*8 points acquired as four regions of interest across two independent planes of view (h), *n=*3 pooled replicates (e,f), *n=*3-195 (i). Data were analyzed by fGSEA with a gene set minimum of 15 and maximum of 500 and 10,000 permutations using the Reactome collection from Molecular Signature Databases (d), Wilcoxon Rank Sum test with Bonferroni correction (f), or two-way ANOVA with Benjamini, Krieger and Yekutieli correction and false discovery rate set at 5% (h).

Next, we sought to further characterize VEOs through single cell RNA sequencing (scRNAseq). scRNAseq identified 12 distinct cell populations that were assigned to five cell types: basal progenitor, basal, parabasal, intermediate, and squamous cells (**Figure 1e, Figure S1b**). The basal progenitor population contained *ITGA6*^+^ *NGFR*^+^ stem cells^40^ and was defined by genes related to proliferation, cell division, and cell cycle regulation (**Figure 1f, Figure S1b, Supplemental data file 1**). Basal cells markers included genes involved in cellular adhesion and immune function, suggesting a dynamic role for this population (**Figure 1f, Supplemental data file 1**). Cell cycle transcripts were upregulated in parabasal and intermediate populations, intermediate cells also showed increased markers of differentiation, and squamous cells displayed increased expression of keratinization genes and innate immunity (**Figure 1f, Supplemental data file 1**). When comparing VEO cell populations to fetal^44^ and adult^45^ vaginal spatial transcriptomics datasets, three squamous markers (*LCN2, SPRR3, SPINK5*) and seven basal markers (*IGFBP7, CXCL14, IFITM3, LGASL1, SERPINF1, KRT15, CAV1*) were shared across studies (**Supplemental data file 1**). While most differentially expressed genes (DEGs) were distinct between studies, expression levels of DEGs showed similar patterns between studies although not reaching statistical cutoffs (**Figure S1d-e, Supplemental data file 1**). Consistent with previous descriptions of keratin expression in the vaginal epithelium^44^, KRT14, a keratin associated with the basal compartment^37^, showed higher basolateral mean fluorescence intensity (MFI) compared to apical expression, while KRT19^46^ had higher apical MFI (**Figure 1g-h, Figure S1f-g**). To contextualize VEOs in the context of clinical specimens and laboratory models, we compared bulk transcriptomics of the five VEO lines to whole vaginal tissue^47^, primary cervical epithelial cells, human vaginal luminal swabs, and immortalized cervical (CIN612)^48^ and vaginal (VK2)^49^ epithelial cells. VEO lines clustered within human vaginal swab and cell line samples, demonstrating a transcriptional profile consistent with vaginal epithelium (**Figure 1i**).

### VEOs model vaginal host-microbe interactions

We evaluated the potential of the five VEO donor lines to investigate host-microbe interactions by exposing them apically to 10^5^ CFU of common vaginal bacteria including health-associated and risk-associated species: *L. crispatus, L. gasseri, L. iners, Gardnerella vaginalis,* group B *Streptococcus* (GBS*, S. agalactiae)*, and UPEC (strain UTI89). Four hours of exposure to live bacteria was well tolerated, with limited release of lactate dehydrogenase, a marker of cell lysis, into the apical media (**Figure 2a**). Bulk transcriptomics revealed unique VEO transcriptional signatures in response to the six species with no evident clustering by more closely related taxa (**Figure 2b**). However, broader pathway enrichment analyses revealed that all isolates downregulated pathways related to DNA repair (**Figure 2c, Supplemental data file 2**). Immune signaling and cellular cycle pathways were downregulated by health associated isolates *L. crispatus* and *L. gasseri* and upregulated by disease or risk-associated isolates *L. iners, G. vaginalis, S. agalactiae,* and UPEC (**Figure 2c, Supplemental data file 2**). We further investigated the epithelial response to UPEC. VEO transepithelial electrical resistance (TEER) was maintained upon UPEC exposure for two to four hours but began to decline at six hours post-infection indicating loss of barrier integrity (**Figure 2d**). At four hours post-infection, scRNAseq with donor line VEO802 revealed an expanded intermediate cell population compared with mock-infected (simulated vaginal fluid, SVF) controls (**Figure 2e**). Four immune related transcripts (*CXCL2, CXCL3, TNFAIP3, NFKBIZ*) were upregulated during UPEC infection across all five cell types. Additionally, elevated *IL1A* (encoding IL-1α) and *CXCL8* (encoding IL-8) were detected in the more apical cell types (**Figure 2f**). In line with transcriptional data, CXCL-2 and IL-8 were detected by ELISA in the apical supernatant six hours post-infection (**Figure 2g-h**). To further define the response to infection across cellular compartments, we performed pathway analysis on single cell transcriptomic populations in line VEO802. Cell cycle and proliferation pathways were differentially expressed between cell types with mitotic spindle, G2M checkpoint, and E2F targets enriched in the progenitor populations, while basal, parabasal and squamous cells upregulated MYC target pathways (**Figure 2i**). Pathways related to barrier maintenance, stress and DNA damage, and immune response were upregulated broadly (**Figure 2i**). Together, these data support use of VEOs as a model to delineate species-specific and shared host-microbe interactions at the vaginal epithelium, even to the resolution of epithelial subtypes.

**Figure 2.**
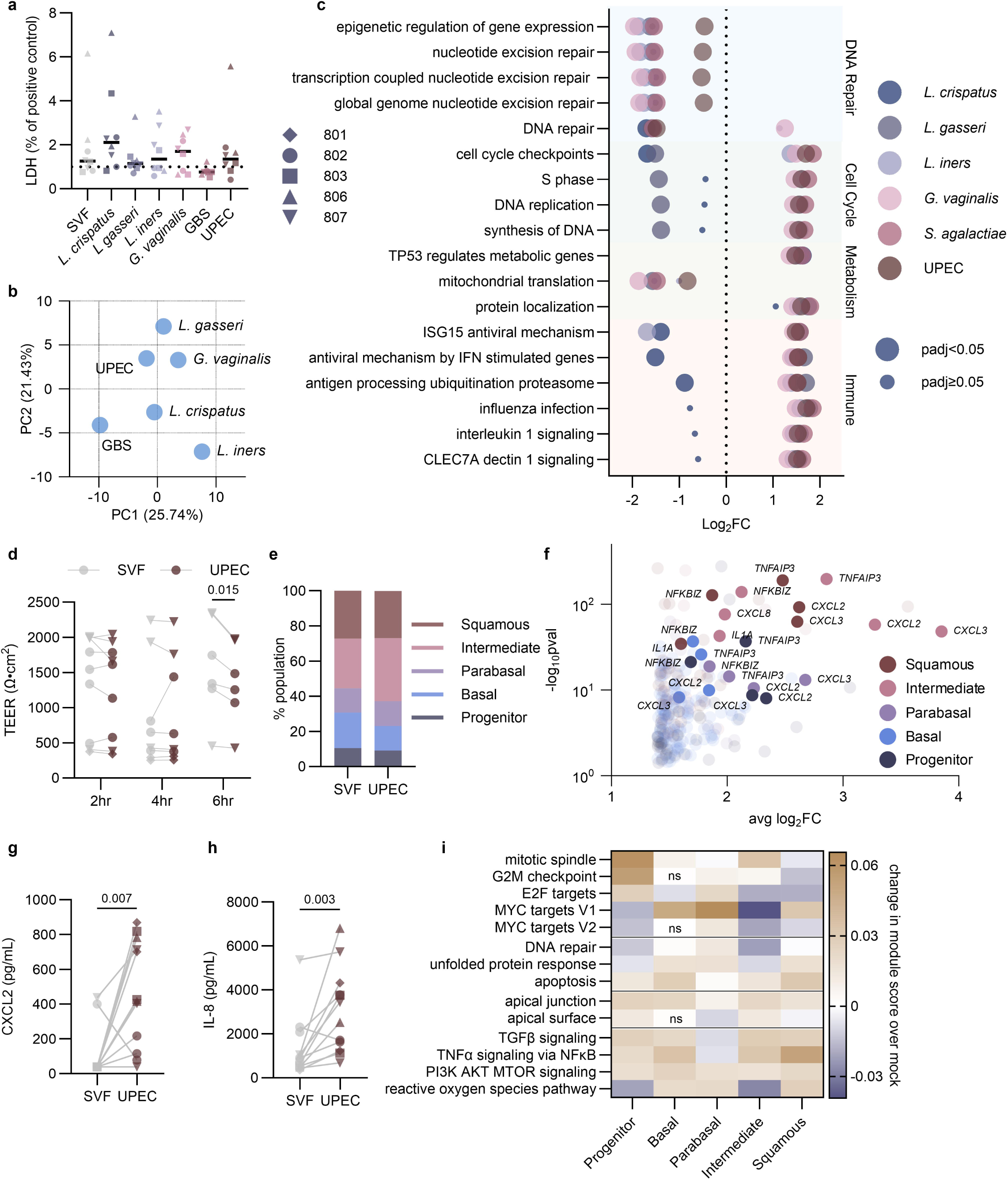
VEOs model host-microbe interactions at the vaginal epithelium. (**a**) Apical lactate dehydrogenase release of VEOs exposed to microbes for 4 hours. (**b**) Principal component analysis of differentially upregulated transcripts in VEOs (donors 802, 803, 806, 807) exposed to microbes for 4 hours. (**c**) Select differentially expressed Reactome pathways of VEOs (donors 802, 803, 806, 807) exposed to microbes for 4 hours. (**d**) Transepithelial electrical resistance (TEER) of VEOs exposed UPEC for 2, 4 or 6 hours. (**e**) Proportion of each cell type in SVF-treated and UPEC-infected VEOs. (**f**) Top 250 differentially expressed genes in UPEC-infected VEO donor 802 colored by cell type. CXCL2 (**g**) and IL-8 (**h**) secreted into the apical media after 6 hours of UPEC infection. (**i**) Differentially expressed Hallmark pathways across cell types in UPEC-infected VEOs (donor 802). Points are shaped by donor (a,d,g,h). Strains used include *L. crispatus* ATCC 33820, *L. gasseri* ATCC 33323, *L. iners* 185, *G. vaginalis* MDAV_004.5, GBS COH1, and UPEC UTI89. Data represent at least two independent experiments (a-d,g,h). *n=*2 replicates across 4 donors (a), *n=*2 pooled replicates across 4 donors (b-c), *n=*2-5 replicates across 2 donors (d), *n=*3 pooled replicates of one donor (e,f,i), *n=*2-3 replicates across 5 donors (g,h). Data were analyzed by Friedman Test with Dunn’s correction for multiple comparisons (a) or with no correction for two groups (g, h), fGSEA with a gene set minimum of 15 and maximum of 500 and 10,000 permutations using the Reactome collection from Molecular Signature Databases (c), two-way ANOVA with Benjamini, Krieger and Yekutieli correction and false discovery rate set at 5% (d), Log2 fold change >1 and Wald tests with FDR adjusted p-value <0.05 (f), or Seurat module scoring using gene sets from the Hallmark collection from Molecular Signature Databased followed by Wilcoxon Rank-sum test with Benjamini, Krieger and Yekutieli correction and false discovery rate set at 5% (i), ns= not significant.

### Modified natural communities provide limited protection

To evaluate longitudinal microbiota-uropathogen dynamics, we adapted mini bioreactor arrays (MBRAs), a continuous flow cultivation system^41^, to human vaginal communities. Vaginal microbial samples from healthy donors, preserved in glycerol, were cultivated under micro-oxic conditions in simulated vaginal fluid plus host components (SVF+) overnight, then transferred to MBRA reactors (**Figure 3a**). Since donor communities were further cultivated prior to experimentation, we refer to these as modified natural communities (MCs) using recently proposed terminology^50^. After 24 hours of static culture in MBRAs, continuous flow was initiated for up to six days with daily sampling (**Figure 3a**). Thirteen communities (**Figure S2a**) representing four community state types (CST I, II, III, and IV)^51^, as well as an *L. acidophilus* dominated community (here designated CST I*La*), were monitored for five days to evaluate MBRA ability to cultivate vaginal communities. Communities from CST I, II, and III maintained an average optical density (OD) at 600nm of 0.442, 0.606, and 0.418, respectively, while communities from CST IV decreased in OD to the level of negative controls over time (**Figure S2b**). MBRA cultivated communities decreased the media pH, consistent with the known acid-producing property of *Lactobacillus* spp. and *Enterococcus*, which emerged as a dominant organism in multiple MBRAs from different CST communities (**Figure S2c**)^52^. Long-read 16S rRNA sequencing showed that *Lactobacillus* species defining CST I, II, and V (*L. crispatus*, *L. gasseri*, and *L. jensenii*) were readily detected in MBRAs (**Figure S2d**). Other common vaginal *Lactobacillus* species, including *L. acidophilus, L. mulieris, L. rhamnosus,* and *L. fermentum*, were also detected (**Figure S2d**). More fastidious species, such as *L. iners* and CST IV associated microbes *P. bivia, G. swidsinskii*, and *U. parvum* did not successfully engraft in MBRAs as measured by 16S rRNA sequencing (**Figure S2d**). Common CST III (*L. iners*) and IV (*G. vaginalis*) species could be cultivated in MBRAs in monoculture, suggesting MBRAs could be used to manually assemble communities representing CST III and IV subsets (**Figure S2e**). In agreement, while alpha diversity metrics were similar between input communities and MBRAs across all CSTs (**Figure S2f-g**), 5 out of 9 MBRA samples from CST I/I*La* and CST II donors partially reflected their input samples, whereas none from CST III and IV donors did as measured by Bray-Curtis distance (**Figure S2h**). This was further visualized by principal coordinate analysis where samples clustered distinctly by source (**Figure S2i**) and CST (**Figure S2j**) along *L. crispatus* and *L. gasseri/paragasseri* driving vectors in CST I and CST II samples, respectively (**Figure 3b**). While MBRA Bray-Curtis distance was high when compared to input (median 0.995), within-MBRA distance was significantly lower (median 0.250), indicating community stability in MBRAs (**Figure S2k**). These data support that MBRAs can be used to cultivate human bacterial consortia from CSTs I and II.

**Figure 3.**
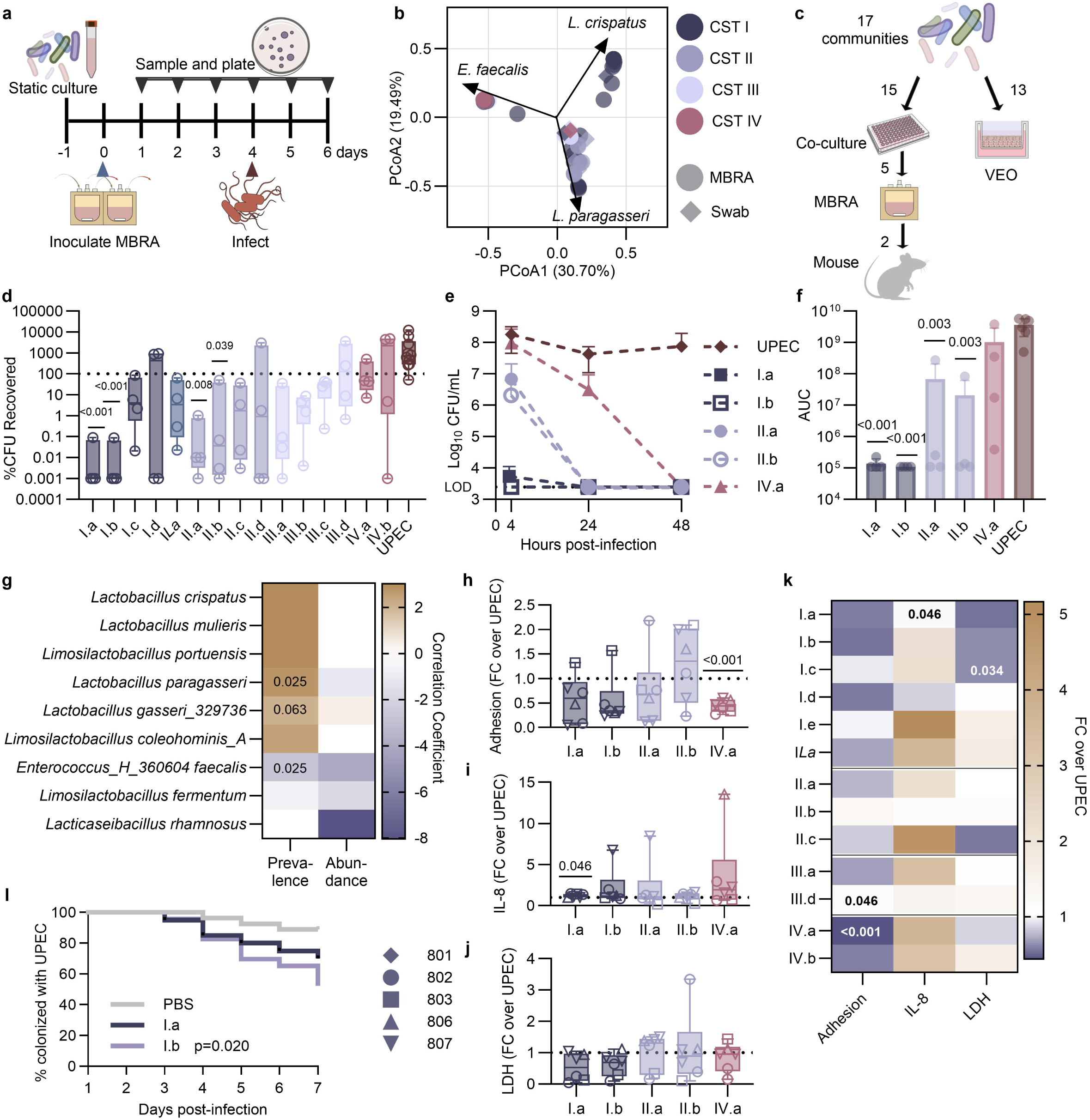
Host-derived communities provide limited protection against UPEC infection in VEOs. (**a**) Modified natural communities were cultivated in SVF+ overnight prior to inoculation into MBRAs, stabilized for 24 hours before continuous flow was initiated, then sampled and/or infected as indicated. (**b**) Principal coordinate analysis of natural communities derived from vaginal swabs and cultivated in MBRAs. Arrows indicate taxonomic features contributing to sample distribution along the arrow. (**c**) Schematic depicting screening pipeline for modified natural communities. (**d**) Proportion of UPEC inoculum recovered from batch coculture screening of modified natural communities. CFU of UPEC recovered over time (**e**) and area under the curve (AUC) (**f**) of UPEC CFU over time for communities screened in MBRAs. (**g**) MaAsLin3 analysis of taxa associated with UPEC clearance and CFU 4 hours post-infection in MBRAs. Fold change in adhesion (**h**) and apical IL-8 (**i**) and LDH (**j**) release from VEOs infected with UPEC after pretreatment with the five modified natural communities tested in MBRAs. (**k**) Heatmap depicting adhesion, IL-8, and LDH for all thirteen modified natural communities screened on VEOs. (**l**) Kaplan-Meyer curve depicting UPEC clearance over time in UPEC vaginally infected mice treated with PBS or modified natural communities. Box and whisker plots show median, all points, and extend from 25th to 75th percentiles. Points are shaped by donor (h-j). Data represent at least two independent experiments. Data were analyzed by one-sample T test against a theoretical value of 100 (d), Kruskal-Wallis test with Benjamini, Krieger and Yekutieli correction and false discovery rate set at 5% (f), generalized linear mixed effects model (g), Friedman Test with Dunn’s correction for multiple comparisons (h-k), or Mantel-Cox log-rank test (l).

We then evaluated anti-UPEC activity of 17 modified natural communities from healthy donors using new (VEOs and MBRAs) and more conventional (batch culture and mice) models (**Figure 3c**). In batch culture experiments, 15 subcultured communities were stabilized for 48 hours, then infected with UPEC (MOI of 1). Four communities (designated I.a, I.b, II.a, and II.b, indicating CST and independent donor ID) significantly inhibited UPEC growth (**Figure 3d**). These four communities, as well as IV.a (a permissive community in batch culture), were advanced to MBRAs to determine their ability to inhibit UPEC under continuous flow. Two communities (I.a and I.b) rapidly cleared UPEC by four hours post-infection, whereas II.a and II.b cleared by 24 hours post-infection and IV.a cleared by 48 hours post-infection, resulting in significantly decreased UPEC AUC in all communities except for IV.a (**Figure 3e-f**). Given the rapid UPEC clearance in some communities, we performed 16S rRNA sequencing of MBRAs immediately before infection to identify species that may contribute to this clearance. *L. gasseri* and/or *L. paragasseri* were abundant in all reactors that cleared UPEC within 24 hours, while *E. faecalis* was most abundant in reactors from IV.a (**Figure S2l**). Generalized multivariable linear modeling correlated *L. paragasseri* prevalence with UPEC clearance at four hours, while *E. faecalis* prevalence was inversely correlated with clearance (**Figure 3g**). Despite robust anti-UPEC activity in microbe-based assays, pretreatment with modified natural communities had limited effects on VEO adhesion, IL-8 production, and cytotoxicity (**Figure 3h-k**). Of the two most potent communities in MBRAs, only I.b significantly reduced UPEC detection in the murine vaginal tract following six daily treatments (57% colonized with UPEC vs. 88% in PBS controls) (**Figure 3l, Figure S2m-n**). Together, these data highlight concurrence of anti-UPEC activity of vaginal communities in microbe-only models, but only limited efficacy in models incorporating the host.

### VEOs stratify *Lactobacillus* anti-UPEC activity

To assess the contribution of individual strains to overall community effects, we isolated 20 unique strains from 9 donors, prioritizing CST I and II communities (**Figure 4a**). Isolates, named by community ID and genus/species two-letter abbreviation, were evaluated for anti-UPEC activity via batch culture and VEO assays, prior to reassembling into isolate consortia (**Figure 4a-c**). A subset of *L. crispatus* (I.c.*Lc*), *L. jensenii* (I.a.*Lj*), *L. gasseri* (I.a.*Lg* and I.d.*Lg*), and *L. fermentum* (I.d.*Lf*) isolates significantly depleted UPEC in batch coculture (**Figure 4b,d, Figure S3a**). Supernatants of two isolates (I.a.*Lj* and I.d.*Lg*) inhibited UPEC growth in deferred antagonism assays, whereas UPEC growth was not impacted in the presence of 1% mixed isomer lactic acid, a concentration greater than that achieved by any isolate (**Figure 4b, Figure S3b**). Two hour pretreatment with eight isolates significantly reduced UPEC adhesion to VEOs (**Figure 4c,e, Figure S3c**), four isolates significantly decreased apical IL-8 secretion (**Figure 4c,f, Figure S3d**), and three isolates decreased LDH release in the presence of UPEC (**Figure 4c,g, Figure S3e**). Isolates from three communities (I.a, I.c, and I.d) displayed robust activity in both microbe-based and VEO screening, whereas some isolates were only active in VEO assays, highlighting the importance of incorporating host screening when evaluating live biotherapeutic candidates.

**Figure 4.**
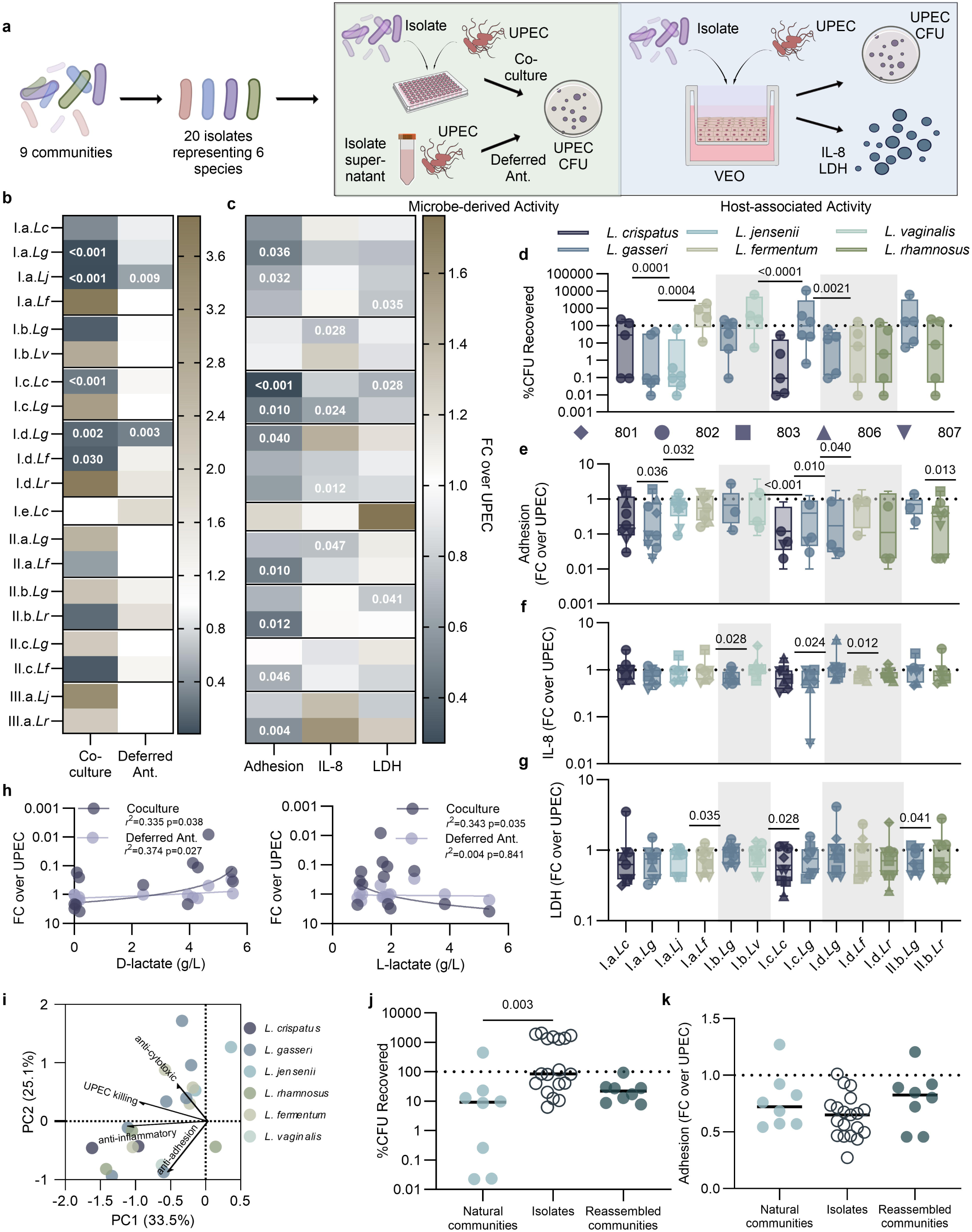
*Lactobacillus* isolates exhibit varied anti-UPEC activity. (**a**) 20 isolates were derived from 9 modified natural communities, then assessed for anti-UPEC activity via co-culture, deferred antagonism, and VEOs. Heatmap depicting microbe-based (**b**) and host-based (**c**) screening of all *Lactobacillus* isolates. Coculture (**d**), adhesion (**e**), IL-8 (**f**), and LDH (**g**) screening results for a subset of isolates. (**h**) Correlation of D- and L-lactate production with anti-UPEC activity in microbe-based assays. (**i**) Principal component analysis of anti-UPEC properties of *Lactobacillus* isolates. Arrows indicate the contribution to variance for a given variable. Comparison of coculture (**j**) and adhesion (**k**) screening for modified natural communities, isolates, and reassembled defined communities. Box and whisker plots show median, all points, and extend from 25th to 75th percentiles. Points are shaped by donor (e-g). Data represent at least two independent experiments. *n=*4-6 (b,d), *n=*1-2 replicates per donor across 5 donor lines (c,e-g), *n=*13 (h), *n=*1-7 (i), *n=*8-19 (j,k). Data were analyzed by one-sample T test against a theoretical value of 1 (b) or 100 (d), Friedman Test with Dunn’s correction for multiple comparisons against the UPEC-only group (c,e-g), simple linear regression (h), or Kruskal-Wallis test with Dunn’s correction for multiple comparisons (j,k).

Lactic acid production is a purported mechanism *Lactobacilli* employ to maintain vaginal health^51^. We observed both D- and L-lactate accumulation in a subset of isolates when grown in SVF, although production was variable within and between species (**Figure 4h, Figure S3f**). D-lactate accumulation in SVF was positively correlated with anti-UPEC activity, whereas L-lactate was inversely correlated with anti-UPEC activity in microbe-based assays (**Figure 4h**). We found no relationship between lactate accumulation in SVF and anti-UPEC activity on VEOs (**Figure S3g-h**), nor did D- and L-lactate directly impact UPEC adherence (**Figure S3i**), perhaps due to the short incubation period. To explore other anti-UPEC mechanisms, we performed whole genome sequencing on a subset of isolates with and without anti-UPEC activity. All isolates encoded genes related to hydrogen peroxide generation^51^ and efflux pump inhibition^53^ (**Figure S3j**). Genes encoding surface molecules known to facilitate epithelial binding and modulate host immune response and adhesion such as exopolysaccharide, S-layer protein, lipoteichoic acid, and fibronectin binding protein^51,54^ were also found in all isolates (**Figure S3j**). We detected several biosynthetic gene clusters via antiSMASH^55^, including ribosomally synthesized and post-translationally modified peptides (RiPPs) and type II polyketide synthases in isolates with and without anti-UPEC activity (**Figure S3j**). Additionally, two isolates encoded lactacin F inducer peptide precursor, a quorum sensing peptide that can trigger bacteriocin production in other *Lactobacillus*, but with no known activity toward *E. coli*^56^ (**Figure S3j**). Isolate screening properties were then incorporated into a principal component analysis, showing isolates with anti-adhesive and anti-inflammatory properties cluster along the same axis while those with direct UPEC killing or anti-cytotoxic properties cluster along PC2 (**Figure 4i**). We next assembled isolates from the same donor sample into isolate consortia, then compared anti-UPEC activity of the reassembled consortia to respective isolate components and the original communities. Modified natural communities and reassembled consortia showed similar levels of anti-UPEC activity in batch coculture screening, with isolates demonstrating variable activity (**Figure 4j, Figure S3k**). In VEO adhesion assays, anti-UPEC activity was comparable across communities, isolates, and reassembled consortia (**Figure 4k, Figure S3l**). Overall, these data support VEOs to identify *Lactobacillus* with anti-UPEC activity that would be missed by traditional batch coculture and support that reassembled consortia can mimic community activity.

### Defined communities provide enhanced anti-UPEC activity

Given the diverse effects of individual isolates, we combined isolates into defined, three strain consortia based on profiles observed in screening. Isolates (I.a.*Lc*, I.d.*Lg*, II.b.*Lr*) included in defined communities (DC) -M (microbe) primarily acted through direct inhibition and/or deferred antagonism of UPEC (**Figure 5a, Figure S4a-b**). DC-H (host) isolate effects were primarily host-mediated (I.c.*Lg*, III.a.*Lj*, II.a.*Lf*), whereas DC-HM (host and microbe) included isolates (I.c.*Lc*, L.a.*Lj*, I.d.*Lr*) that acted through both direct inhibition and host modification (**Figure 5a, Figure S4a-b**). As a control, we included a neutral community (DC-N) composed of isolates that had minimal anti-UPEC activity during screening (**Figure 5a, Figure S4a-b**). DCs were assembled by combining individually grown isolates in equal proportions (**Figure 5a**). After four days of cultivation in MBRAs, DCs were infected with 1×10^7^ CFU UPEC. Four hours post-infection, UPEC was undetectable in DC-M and DC-HM MBRAs and was also significantly decreased in DC-H four hours post-infection (**Figure 5b-c**). DC-M, DC-H, and DC-HM retained a significant decrease in UPEC at 24 hours post-infection, at which a second UPEC dose was administered (**Figure 5b, Figure S4c**). By four hours post second infection, DC-M, DC-H, and DC-HM significantly reduced UPEC (**Figure 5b,d**), while all DCs reduced UPEC 24 hours post second infection (**Figure 5b, Figure S4d**). Next, we determined the ability of DCs to displace UPEC from MBRAs. UPEC was allowed to stabilize in MBRAs for four days, then treated with 3×10^8^ CFU of DCs. While no differences were observed at earlier timepoints, DC-HM displayed a two-log reduction in UPEC at 48 hours post-treatment (**Figure 5e, Figure S4e-g**). 16S rRNA sequencing showed most DCs reassembled similarly to their inoculum (1:1:1), although DC-N composition in MBRAs was consistently dominated by II.b.*Lg* at all time points (**Figure S4h-k**). Relationships between taxa abundance and UPEC burden could only be determined for pathogen displacement experiments due to limited UPEC recovery from DC infection experiments. Within DC-H, I.c.*Lg* abundance was significantly correlated with UPEC CFU, while II.a.*Lf* was inversely correlated with UPEC, but no other significant correlations were detected (**Figure S4l**). We then evaluated DC activity in batch culture against other UPEC strains and known urogenital pathogens^57^. DC-HM was broadly active against UPEC strains UTI89, CFT073, and VAU051, as well as vaginal *E. coli* isolate III.a.*Ec*, whereas DC-H showed inhibition of III.a.*Ec* only (**Figure 5f, Figure S4m-p**). DC-HM and DC-H were active against other species including *K. pneumoniae* and Staphylococcal spp. *S. saprophyticus* and *S. aureus* (**Figure 5f, Figure S4q-s**). No consortia significantly inhibited growth of GBS or fungal *C. albicans* (**Figure 5f, Figure S4t-u**).

**Figure 5.**
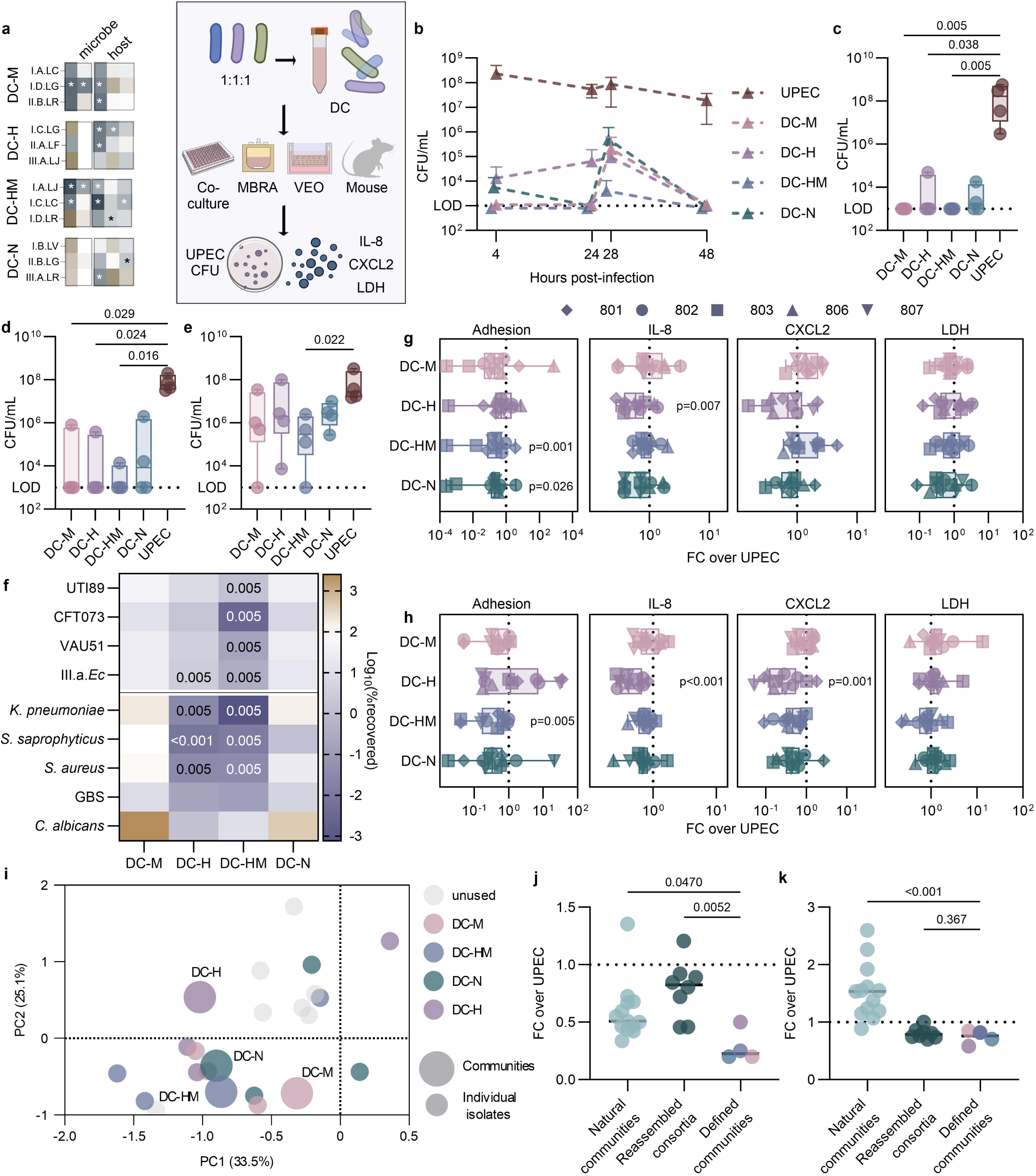
Host-informed defined communities show enhanced anti-UPEC and immunomodulatory capacity over natural communities. (**a**) Schematic depicting defined community composition based on individual isolate screening results from Fig. 4b-c, assembly at a 1:1:1 ratio, and characterization in MBRAs, VEOs, and murine models. (**b**) UPEC CFU over time after introduction to stabilized DCs in MBRAs. UPEC CFU recovered from infected DCs 4 hours post first infection (**c**) and second infection (**d**). (**e**) UPEC CFU recovered from MBRAs 48 hours post-treatment with DCs. (**f**) Heatmap depicting log_10_-transformed proportion of inoculum recovered from plate-based coculture of DCs with UPEC (UTI89, CFT073, VAU051, III.a.*Ec*), *K. pneumoniae, S. saprophyticus, S. aureus,* GBS, and *C. albicans*. Fold change in adhesion and apical IL-8, CXCL2, and LDH secretion in VEOs either pretreated with DCs prior to UPEC infection (**g**) or first infected with UPEC and treated with DCs (**h**). (**i**) Principal component analysis depicting DC properties alongside isolate properties. Median fold change in UPEC adhesion (**j**) and apical IL-8 secretion (**k**) in VEOs comparing modified natural communities, reassemble isolate consortia, and host-informed defined communities. Box and whisker plots show median, all points, and extend from 25th to 75th percentiles. Points are shaped by donor (g,h). Data represent at least two independent experiments. *n=*4 (b-e), *n=*4-5 (f), *n=*2-3 replicates per donor for 5 donors (g-h), *n=*4-13 conditions per group representing the median of 1-3 replicates per donor across 5 donors (j,k). Data were analyzed by Kruskal-Wallis with Dunn’s correction for multiple comparisons (c-f,j,k), or Friedman Test with Dunn’s correction for multiple comparisons against the UPEC-only group (g-h).

To assess activity on organoids, VEOs were pretreated with DCs for 2 hours prior to infection. DC-HM, and DC-N significantly reduced UPEC adhesion to VEOs, while DC-H significantly reduced apical IL-8 (**Figure 5g, Figure S5a,b**). Pretreatment did not change CXCL2 expression or LDH release (**Figure 5g, Figure S5c-d**). We then tested the ability of DCs to displace a pre-established UPEC infection in VEOs. DC-HM significantly reduced adhesion in this format, while DC-H reduced IL-8 and CXCL2 release (**Figure 5h, Figure S5e-h**), together supporting consistent UPEC adherence reduction with DC-HM and immunomodulatory effects of DC-H. We then tested DC-H and DC-HM in a mouse model of UPEC vaginal colonization. While we observed no change in vaginal luminal UPEC CFU or tissue burdens (**Figure S5i-j**), DC-HM significantly reduced time to UPEC clearance compared to mock treatment (**Figure S5k**). Despite immunomodulatory effects on VEOs, DCs did not impact vaginal luminal MIP-2 (murine CXCL2) (**Figure S5l**). When visualized as a PCA based on screening phenotypes (**Figure 5i**), DCs and their constituent isolates displayed weak clustering (two clusters by K means clustering, mean silhouette coefficient ∼0.43, p = 0.14). DC-M clustered with its three isolates, DC-HM clustered with two of its isolates, and DC-H and DC-N only clustered with one of their isolates, indicating preassembly properties do not reliably predict community effects. While DCs and modified natural communities similarly reduced murine vaginal colonization (**Figure S5m-o**), on VEOs, DCs showed more pronounced anti-UPEC adherence compared with modified natural communities and reassembled communities, as well as greater IL-8 reduction compared with modified natural communities (**Figure 5j-k**). Together, these data support a novel platform incorporating VEOs to identify candidate vaginal therapeutic microbes with diverse mechanisms of preventing and treating pathogen colonization at the human vaginal mucosa.

## DISCUSSION

Despite preclinical efficacy in immortalized cell lines and mouse models^58–61^, vaginal microbial therapeutics have shown mixed results in preventing UTI in humans, highlighting a potential discordance between *in vitro* selection methods and human physiology. To surmount this, we used VEOs to select vaginal *Lactobacillus* with anti-pathogen properties at the vaginal surface. Cellularly complex VEOs recapitulated the histological architecture of the vaginal epithelium such as distinct keratin expression across basal to apical regions and loss of nuclei in the most superficial layers. Transcriptionally, VEO squamous and basal cell populations aligned with prior characterization of the human vaginal epithelium^44,45^, whereas parabasal and intermediate populations showed less concordance, perhaps reflecting the absence of *in situ* stimuli in this model and/or technical differences between spatial and single-cell transcriptomic approaches. Genetic and environmental factors are correlated with vaginal microbiota composition^32,62^, yet underlying mechanisms are unclear. Although our noninvasive sampling enabled generation of VEOs from five unique donors, a relatively limited demographic range of race and ethnicity was captured. Expanding the cohort to capture a higher number of unique donors and a larger range of donor race and ethnicity would improve the screening pipeline by increasing the diversity of underlying factors (e.g., genetic and epigenetic variance) that likely impact responses to live biotherapeutics. Furthermore, VEOs lack several physicochemical characteristics of the vaginal environment, such as sheer forces, acidic pH, and a substantial gel-forming mucus layer primarily produced by cervical goblet cells^63^. Although we demonstrated microbe-driven alterations in epithelial immune signaling, VEO interactions with immune cells were not modeled. Incorporating immune cells through organoid-immune coculture systems will therefore be an important future direction^64–66^. Critically, while VEOs can model the vaginal epithelial ecosystem as a reservoir for uropathogens, they cannot capture bacterial translocation from the vagina to the urinary tract. The UPEC vaginal niche is only beginning to be characterized^8^. While we did not evaluate UPEC localization in VEOs, single-cell transcriptomics revealed cell-type-specific responses to UPEC exposure, including induction of immune-related genes in intermediate and basal cell populations, similar to patterns observed across different vaginal microbiota compositions *in situ*^45^. Finally, whereas our study modeled acute UPEC exposure, longer-term VEO UPEC co-culture is necessary to assess host and bacterial adaptation to prolonged colonization.

As an emerging field, the conditions required to reproducibly recreate vaginal microbial communities *ex vivo* remain incompletely defined. Serial passaging of *Lactobacillus*-predominant human vaginal communities consistently reassembles *L. crispatus-*dominant communities in bacteriological MRS media^33^. Although *Lactobacillus* spp. exhibit altered growth and transcriptional profiles in SVF compared with MRS^67^, continuous-flow MBRA cultures using SVF supplemented with host components successfully recapitulated *L. crispatus-* and *L. gasseri-*dominant CSTs. As a critical limitation of this current MBRA model, CST III and IV, each representing a substantial portion of the population^68^, were not reproducibly maintained, thus UPEC and defined microbial dynamics could not be evaluated in these CSTs. Other studies have recovered complex microbial communities following cultivation on immortalized vaginal epithelial cells^69^, suggesting that host-derived factors can influence growth and community structure. Although *L. iners* could be cultivated under MBRA conditions in monoculture, its reduced genome, slower growth rate, and reliance on exogenous nutrients^29,70^ may explain its poor persistence in multispecies communities. Consistent with this possibility, prevalent CST IV-associated taxa *Gardnerella* could also be cultivated in monoculture using SVF with host components, but CST IV communities were not successfully maintained. These findings suggest the differential growth kinetics and nutritional requirements of individual taxa may therefore necessitate *in vitro* assembly of fastidious communities from constituent isolates. Several groups have demonstrated cultivation of synthetic vaginal microbial communities using microdroplets, serial passage, assembled biofilms, and microphysiologic systems^33,71–73^, although these approaches have primarily relied on batch culture in bacteriological media. While incorporation of SVF and host components provides a more physiologically relevant nutritional environment, MBRAs still lack critical environmental, hormonal, and metabolic fluctuations that influence the vaginal microbiota composition and function^32,52,74^. Additionally, although *Candida* spp. colonize the reproductive tract of approximately 20% of the population, our studies focused exclusively on bacterial species and thus did not capture potentially important interkingdom interactions^75^.

Microbial-based interventions are in development for a range of female reproductive tract conditions, including vulvovaginal candidiasis, infertility in assisted reproductive technologies, and preterm birth, with varying success^76–78^. However, vaginal live biotherapeutics have been most extensively studied in the context of bacterial vaginosis (BV), a disease of microbial dysbiosis that recurs in half of patients following antibiotic treatment^79^. Oral probiotics have proven largely ineffective, with limited evidence that orally administered strains reach or persist in the vagina^32^. In contrast, vaginal administration of single or multi-strain *L. crispatus*-containing therapeutics has shown greater promise, reducing BV recurrence and inflammatory markers of disease^27,80,81^. Despite up to 65% of patients showing BV resolution, only one-third of patients achieve a *L. crispatus*-dominant vaginal microbiota after 12 weeks of treatment^27,80^. The specific factors governing *L. crispatus* establishment remain elusive, yet both *in vitro* and clinical observations support a role for interspecies *Lactobacillus* metabolic coordination in shifting community structure towards *Lactobacillus* dominance^27,32,33^. Together with evidence from the intestinal microbiota data that multi-species *Lactobacillus* communities can enhance resilience to infection^82^, these findings suggest that mixed species *Lactobacillus* communities may provide greater functional resilience than single-species therapeutics. Vaginal microbiota transplant has also shown preliminary efficacy; however, existing studies are small, most patients require multiple transplants, and the approach remains technically and clinically challenging due to extensive safety screening and limited donor material^83,84^. Given these observations, we assembled defined consortia containing multiple vaginal *Lactobacillus* species to leverage the potential ecological resilience of multispecies communities in displacing UPEC, representing a temporary prophylactic or therapeutic intervention rather than an effort to establish prolonged colonization of a stable vaginal community. Although we demonstrated stable assembly of multi-strain communities in MBRAs, we did not evaluate their dynamics on VEOs or in mice, which harbor a microbiota that differs substantially from humans^85^. Moreover, we did not test conditions modeling a sub-optimal vaginal microbiota or antibiotic treatment, both of which have been correlated with live biotherapeutic efficacy^27,86^. Lastly, although we found potential activity against multiple uropathogen species in a subset of defined microbial communities, we did not assess their effects on other common vaginal microbes or host immune components.

In summary, we present VEOs as a scalable, genetically and cellularly complex model of the human vaginal epithelium for identifying therapeutic candidates and designing defined microbial consortia with specific functions against pathogen colonization. By pairing direct antimicrobial phenotyping with VEO-informed host responses across multiple donors, we designed defined microbial communities with superior *in vitro* anti-UPEC activity compared with *de novo*-assembled communities. Together, these findings illustrate the predictive potential of this integrated pipeline to accelerate the development of microbial therapeutics candidates with increased antimicrobial potency for women’s health.

## METHODS

### Bacterial strains and cultivation

*E. coli* strains UTI89^87^, CFT073^88^, VAU051 (human urine isolate from a UTI), and III.a.*Ec* (human vaginal isolate), *K. pneumoniae* (KPPR1), *S. saprophyticus* (ATCC 15305), and *S. aureus* (MN8) were grown to stationary phase in Luria broth (LB, Hardy Diagnostics) with aeration at 37°C for at least 16 hours. UTI89 Strep^R^ ^85^ was grown as above with 500 µg/mL streptomycin added to media. Human vaginal *Lactobacillus* isolates (I.a.*Lc*, I.a.*Lg*, I.a.*Lj*, I.a.*Lf*, I.b.*Lg*, I.b.*Lv*, I.c.*Lc*, I.c.*Lg*, I.d.*Lg*, I.d.*Lf*, I.d.*Lr*, I.e.*Lc*, II.a.*Lg*, II.a.*Lf*, II.b.*Lg*, II.b.*Lr*, II.c.*Lg*, II.c.*Lf*, III.a.*Lj*, III.a.*Lr*, *L. iners* 185, *L. crispatus* ATCC 33820, and *L. gasseri* ATCC 33323) and *Gardnerella vaginalis* (MDAV_004.5, TPS_007.5) were grown to stationary phase in NYCIII (*L. jensenii, L. iners, G. vaginalis*) or MRS (all others) at 37°C in micro-oxic conditions (1% oxygen) for at least 36 hours. *S. agalactiae* (COH1, ATCC BAA-1176) and *C. albicans* (CLCA10)^89^ were grown to stationary phase at 37°C in Todd-Hewitt broth (Hardy Diagnostics) under aerobic conditions for at least 16 hours. Unless otherwise indicated, UPEC strain UTI89 was used for all UPEC experiments.

### Organoid generation and cultivation

Vaginal brushings were self-collected using a cytology collection brush (Puritan 25-2188) by healthy, reproductive age donors during menstruation. Donors were instructed to insert the swab 2 inches into the vaginal cavity and to brush the vaginal mucosal surface 20 times (10 times vertically and 10 times horizontally) over the same ∼2 cm^2^ area with moderate pressure, sufficient to dislodge surface epithelial cells but not sufficient to cause epithelial damage or more than mild irritation. Brushes were immediately submerged in propagation media which was modified from Lohmussaar et al.^90^. VEO media includes noggin (1%), RSPO1 (10%), FGF-10 (100 ng/mL, Peprotech 100-26-100UG), FGF-7 (25 ng/mL, Peprotech 100-19-100UG), forskolin (10 µM, Stem Cell Technologies 72112), A83-01 (500 nM, Stem Cell Technologies 72022), Y-27632 (10 µM, R&D Systems 1254), B27 supplement (1%, Gibco 17504044), N-acetylcystein (1.25 mM, Sigma Aldrich A9165), nicotinamide (2.5 mM, Sigma Aldrich N0636), N2 supplement (1%, Gibco 17502048), and p38 inhibitor SB202190 (1 mM, Stem Cell Technologies 72632) in Advanced DMEM/F12 + HEPES + L-glutamax + Pen/Strep (Gibco 12500062). CEO media is VEO media with the addition of EGF (50µg/mL, Peprotech AF-100-15-100UG), β-estradiol (3.671 mM, Fisher Scientific 501848160, WNT activator CHIR (10mM, Sigma Aldrich SML1046-5MG), and 50% (v/v) conditioned medium from L-WRN (ATCC CRL-3276) cells. Vaginal brushings were then dissociated in dispase II solution with gentle agitation for 2 hours at 4°C. After dissociation, cell suspensions were washed three times in DMEM-F12 + HEPES + L-glutamax + Pen/Strep before embedment in Matrigel (Corning CLS356231). Embedded cell suspensions were then covered in VEO or CEO propagation media and incubated at 37°C, then propagated to expand and freeze. Organoids were cryopreserved in Recovery Cell Culture Freezing Medium (Gibco 12648010) and stored in liquid nitrogen. For experiments, three-dimensional spheroids were collected in PBS + 0.5mM EDTA (Sigma C980U63), centrifuged, then dissociated using trypsin (0.05%, Corning 25-053-CI). Then, 10^5^ cells were added to a collagen IV (Sigma Aldrich C5533) coated 6.5 mm transwell (0.4µm pore, Corning 3470) or 96-well plate. Propagation media was added to the basolateral and apical compartment of the transwell. After 2 days, allowing monolayers to form, the apical media was removed to differentiate VEOs or CEOs at an air-liquid interface for 5 days. For 96-well plates, VEOs were differentiated with apical VEO propagation media for 7 days.

### Brightfield and immunofluorescence microscopy

Two dimensional organoids on transwells were removed from inserts, then placed in 10% neutral buffered formalin (VWR HT501128-4L) for 10 minutes. Transwells were transferred into cassettes and placed in 70% ethanol for storage. Formalin fixed transwells were dehydrated then embedded in paraffin (VWR 78510-408). 5 µm sections were cut 1/3 of the way into each paraffin block and mounted on positively charged glass slides. H&E slides were stained with hematoxylin and eosin (Abcam AB245880). PAS slides were stained with 0.5% periodic acid solution (Sigma P7875-100G), Schiff reagent (VWR 100504-432), and counterstained with hematoxylin (VWR 41810-446). H&E and PAS slides were imaged in brightfield on an Echo Revolve microscope at 40X magnification. Immunofluorescence was performed by rehydrating slides, then performing antigen retrieval with hot citrate buffer. Slides were stained with either anti-keratin-14 (1:100, Thermo Fisher M15-11599) or anti-keratin-19 (1:100, AbCam AB7754) overnight at 4°C, then treated with secondary anti-mouse IgG FITC (1:100, Invitrogen A28175) and anti-Pankeratin eFluor 660 (1:10, Invitrogen 50900382) for two hours at room temperature. Hoescht (1ug/mL) was added for five minutes, then tissues were mounted in ProLong Diamond (Thermo Fisher P36961) under a glass coverslip. Stained slides were imaged at 400X magnification on an Olympus IX83 confocal microscope. Deconvolution was performed oncellSens imaging software (v4.1 Build 26283), and image editing and fluorescence intensity quantification were performed with ImageJ (v1.54t). Fluorescence intensity was determined by selecting two equally sized regions of interest (ROIs) in parallel on the apical and basolateral side of each slide. Four paired ROIs were quantified per field of view for two nonoverlapping fields of view per slide.

### Microbial exposure and treatment of organoids

Simulated vaginal fluid (SVF) was prepared as described without addition of lactic acid^91^. For microbial stimulation, *de novo* community and isolate experiments, organoids in 96-well plates had apical media removed, then communities (1:1000 dilution) or individual strains (10^5^ CFU) were resuspended in 100 µL fresh SVF and added to the apical surface of each well. Plates were gently centrifuged at 200 × *g* for 2 minutes, then incubated at 37°C. Two hours later, apical supernatant and non-adhered bacteria were removed and stored at −20°C. UTI89 Strep^R^ (10^5^ CFU) was washed, resuspended in 100 µL SVF, and added to the apical surface, then plates were gently centrifuged as above and incubated at 37°C. After two hours, apical supernatant was removed and stored at −20°C. Each well was then washed and treated with 0.25% trypsin (Fisher MT25053CI) for 8 minutes at 37°C. 0.025% Triton-X 100 (Santa Cruz Biotechnology sc-29112A) was then added to each well and pipetted 30 times to lyse the cells. Cell lysate was serially diluted and plated on LB agar with 500 µg/mL streptomycin to quantify UTI89 CFU. For DC pretreatment experiments, basolateral VEO media was replaced with DMEM/F12 (Fisher 12-634-010) one day prior to experiments. VEOs in transwells were treated with DCs (1:1000 dilution) washed and resuspended in SVF as described above. After two hours, apical supernatant and planktonic bacteria were removed, then organoids were infected with UTI89 Strep^R^ as described above for four hours. Apical supernatant was removed, organoids were lysed, and lysate were plated as described. In pathogen displacement experiments, organoids were first infected with UTI89 Strep^R^ for two hours, then treated with DCs for four hours.

### Bulk RNA sequencing of vaginal organoids

Organoids were dissociated from transwells by gently pipetting 500 µL RNAprotect (Qiagen 74134) against the cell layer. RNA extractions were performed on the entire dissociated cell layer using the RNeasy Plus Mini Kit (Qiagen 74134). RNA sequencing was performed by Novogene, with library construction and sequencing completed via Illumina NovaSeq platform. Hisat2 (v2.0.5) read mapping was performed to reference genome GRCh38 and quantified using featureCounts (v1.5.0-p3). DESeq2 (v1.42.0) was used to normalize raw counts and analyze differential gene expression. The R packages enhanced volcano, ashr LFC shrinkage, and fGSEA (v1.28.0) were used for data visualization and gene set enrichment. Gene set enrichment analysis was performed with 10,000 permutations, a minimum gene set of 15 and maximum of 500 genes, and the Reactome gene set collection from the Molecular Signatures Database.

### *In vivo* metatranscriptomics

Participants included in this analysis were enrolled in MOMENTUM or GRACE, two prospective observational cohort studies that enrolled individuals at the University of Pennsylvania Hospital or Mount Sinai Hospital. MOMENTUM enrolled pregnant Black individuals and GRACE enrolled individuals with varying clinical progression of cervical Human papillomavirus. MOMENTUM participants included in this study delivered at term, and GRACE participants included in this study were HPV negative, healthy controls. Physician-collected flocked swabs were stored and eluted in C2.1 buffer (Qiagen). Total RNA was extracted from 200µL of swab eluate in C2.1 buffer (QIAGEN) using the Zymo Direct-zol RNA extraction kit. Ribosomal RNA was depleted with the NEBNext rRNA Depletion Kit v2 (Human/Mouse/Rat) and the NEBNext rRNA Depletion Kit (Bacteria). RNA quality and yield were assessed using an Agilent BioAnalyzer GX and Qubit fluorometer. The RNA libraries were prepared using the NEBNext Ultra II RNA Library Prep Kit with dual unique indices. Libraries were pooled and sequenced on a NovaSeq 6000 platform with a target of 45 million 150bp read pairs per sample. Human reads were identified and separated from the metatranscriptome using BMTagger (ftp://ftp.ncbi.nlm.nih.gov/pub/agarwala/bmtagger, default settings) and the GRCh38 reference human genome. Human reads were processed using fastp^92^ (v0.21), and ribosomal RNA reads were removed using SortMeRNA^93^ (v2.1b). Human reads were mapped to GRCh38 using Hisat2^94^, and gene counts were generated using featureCounts^95^.

### *In vitro* transwell cell culture and bulk RNA sequencing

We established 3D-transwell cell culture models with three different epithelial cell types co-cultured with BJ fibroblasts: VK2 vaginal cells, HcEc primary cervical cells (Lifeline Cell Technology, Lot#06226, #06227 and #10822), and CIN612 primary cervical cancer cells^96^. VK2 vaginal cells were cultured in Keratinocyte media (GIBCO-BRL 17005-042) supplemented with epidermal growth factor (5ng/mL) and bovine pituitary extract (50µg/mL). HcEc and CIN612 cells were cultured in ReproLife™ CX Cervical Epithelial Medium (Lifeline Cell Technology Cat# LL-0072). BJ fibroblasts were cultured in Dulbecco’s Modified Eagle Medium + 10% fetal bovine serum. All cultures were maintained without antibiotics and incubated at 37°C, 95% Air and 5% CO_2_. Transwell inserts (Corning Cat#3378) were set up according to Edwards et al^97^. Briefly, the basal side of the inserts were coated with Rat Tail Collagen I (Corning Cat# 354236) and 3 × 10^4^ BJ fibroblasts. After a 48-hour incubation, 1 × 10^5^ epithelial cells were seeded on the apical side. Following epithelial cell seeding, culture medium was supplied to both apical and basolateral compartments of the inserts for 96 hours. Thereafter, only the basolateral medium was replenished, and the apical compartment was maintained without medium to establish an air-liquid interface (ALI). ALI was maintained for 5-7 days before inserts were excised and prepared for RNASeq. The excised insert was placed directly into 100µL of Zymo DNA/RNA Shield (Cat# R1100) and vortexed for 45-60 sec. The 100µL was submitted to Plasmidsaurus for extraction, library preparation, and sequencing. Bioinformatic analyses were completed by Plasmidsarus. Briefly, quality-filtered reads were aligned to the GRCh38 reference genome using STAR aligner v2.7.11 with non-canonical splice junction removal and output of unmapped reads, followed by coordinate sorting using samtools v1.22.1. Gene-level expression quantification was performed using featureCounts (subread package v2.1.1) with strand-specific counting, multi-mapping read fractional assignment, exons and three prime UTR as the feature identifiers, and grouped by gene_id.

### Single cell RNA sequencing

VEO transwells were infected with UTI89 or treated with SVF as a control, as described above. After four hours, supernatant was removed and cells were washed with 0.1% EDTA in PBS. Cells were dissociated from the transwell with 0.05% trypsin. Cell recovery solution (Fisher CB-40253) was added to the transwell and pipetted 10 times to dissociate cell layers. Dissociated cells were then incubated in accutase for 30 minutes at 37°C, pipetting twice during the incubation period. Cells were then washed and resuspended in DMEM/F12. Three replicate wells were pooled for the SVF condition, and four replicate wells were pooled for the UTI89 condition. BCM Single Cell Genomics Core prepared RNA libraries using the Chromium Single Cell 3’ v3 (10x Genomics) kit following their standard methods. Sequences were aligned to the human reference genome (GRCh38 2024-A pre-built reference by 10x Genomics) using the Cell Ranger pipeline (10x Genomics, v8.0.0). Subsequent analysis was performed using R (v4.3.3) Seurat (v5.1.0). Quality filtering retained cells with >200 transcripts, <4000 transcripts, and 15% mitochondrial transcripts, for a total of 73,851 cells. Data was normalized with the SCTransform algorithm, regressing out percent mitochondrial transcripts. UMAP dimensional reduction was performed, and the first 12 principal components were retained. Clusters were identified with the Leiden algorithm at a resolution of 0.4. Cell types were assigned for each cluster based on 3 qualities: top marker genes as determined by Wilcoxon Rank Sum test with Bonferroni correction, and cell cycle score as determined by Seurat CellCycleScoring, and expression of marker genes for vaginal epithelial layers in spatial transcriptomics studies^44,45^. Differentially expressed genes between infected and mock-infected samples were determined for each cell type via Wilcoxon Rank Sum test on average expression levels followed by Bonferroni correction. Differentially expressed pathways between infected and mock-infected samples were determined for each cell type by scoring all cells with Seurat AddModuleScore for each of the 50 hallmark gene sets on the Molecular Signatures Database and comparing module scores via Wilcoxon Rank Sum test on average expression levels followed by Bonferroni correction. Values in the heatmap were obtained by subtracting the average module score of mock-treated cells from the average module score of infected cells. All figures were created in R (v4.3.3) with Seurat (v5.1.0), python (v3.13.7) with seaborn (v0.13.2), or GraphPad Prism (v11.1.0).

### Bulk RNA sequencing multi-study comparative analysis

Nine unique bulk RNA-sequencing studies were used for comparative analysis: VEO transwell cultures, *in vitro* transwell cell cultures, MOMENTUM, GRACE, and 4 GTEx project datasets (vagina, ectocervix, endocervix, uterus, skin).The GTEx skin dataset contained 651 samples and was randomly subset to retain 30% of samples, leaving 195 skin samples for downstream analysis. Counts tables from each study were concatenated into one table. To correct between-study variation due to technical differences, the batch correction algorithm ComBat-Seq was applied in via InMoose (v0.9.1) in python (v3.13.7), with each independent study designated as a separate batch. The corrected data were then normalized with variance stabilizing transformation (VST) via DESeq2 (v1.50.2) in R (v4.5.3). Finally, scaling and principal components analysis were applied via sklearn (v1.7.2) StandardScaler and PCA in python. The PCA coordinates were plotted in python with seaborn (v0.13.2).

### TEER, cytokine, and lactate dehydrogenase quantification in organoid supernatant

Transepithelial electrical resistance (TEER) was measured using a Millicell ERS-2 resistance system with a MERSSTX01 electrode (Millipore). An empty transwell was used to measure baseline transwell resistance. Apical and basolateral supernatant from infected organoids was collected after infection. Supernatant was then assessed by ELISA for expression of IL-8 (R&D Systems DY208) and CXCL2 (R&D Systems DY276-05) according to manufacturer instructions. Samples were diluted 1:5 in sample diluent (PBS with 0.1% bovine serum albumin) prior to analysis. Apical LDH release was quantified using CyQUANT LDH Cytotoxicity Assays (Thermo Fisher C20300) according to manufacturer instructions. Samples were diluted 1:5 in PBS prior to analysis. All colorimetric assays were analyzed using a BioTek Cytation 5 Imaging Plate Reader.

### Vaginal swab sampling and microbial isolation

Healthy, reproductive age (18-45 years) donors were instructed to self-collect vaginal swabs (Fisher Scientific 22-363-583) by inserting swabs two inches into the vaginal cavity, then rotating the swab four times clockwise and four times counterclockwise against the vaginal wall. Microbial communities were dissociated from swabs in sterile PBS under micro-oxic conditions (1% oxygen), with a portion preserved in 20% glycerol and stored at −80°C and another portion saved for 16S rRNA sequencing. Isolates were generated by inoculating glycerol stocks into either MRS, NYCIII, or SVF+ and incubating at 37°C for 48 hours at 1% oxygen. Cultures were then serially diluted and plated on either MRS, NYCIII, or CHROMagar Orientation (CHROMagar RT412) agar. Individual colonies were selected based on morphology, then serially plated on matching media for at least two passages.

### Bacterial coculture assays

Laked sheep blood (Thermo Scientific R54012) and lysed vaginal epithelial cell line VK2 (ATCC CRL-2616) were added at 1% v/v to generate SVF plus host components (SVF+). Communities or isolates were grown in SVF+ for 48 hours in micro-oxic conditions. Communities (1:100 dilution) or individual strains (10^6^ CFU) were resuspended in 100 µL fresh SVF and infected with 10^6^ CFU UTI89, CFT073, VAU051, III.a.*Ec*, COH1, KPPR1, ATCC 15305, MN8, or CLCA10. Cocultures were incubated overnight at 37°C in micro-oxic conditions. After incubation, cocultures were serially diluted and plated on CHROMagar Orientation and CFU were enumerated.

### 16S rRNA sequencing

Quick-DNA Fungal/Bacterial Microprep kit (Zymo Research D6007) was used to extract bacterial DNA from vaginal swabs resuspended in PBS, while Quick-DNA Fungal/Bacterial Miniprep kit (Zymo Research, D6005) was used for higher biomass MBRA samples. The 16S rRNA gene was amplified using PCR primers 27F/1492R using the HotStarTaq Plus Master Mix Kit (Qiagen, 203645). SMRTbell libraries (Pacific Biosciences) were prepared according to the manufacturer’s instructions, then sequenced at MR DNA (www.mrdnalab.com) on the PacBio Sequel following the manufacturer’s guidelines. Each library was then subject to Circular Consensus Sequencing (Pacific Biosciences). CCS sequencing data was then depleted of barcodes, oriented 5’ to 3’, sequences <150bp removed, and sequences with ambiguous base calls removed. Data was denoised using Deblur through the DADA2 plugin on QIIME2 v with taxonomic assignments determined using the naïve bayes sklearn classifier trained on the GreenGenes OTUs database (13_8, 99% sequence similarity). Dataset decontamination included filtering out OTUs that appeared in fewer than 2% of samples and removal of known DNA extraction contaminants. After filtering, total OTUs remained out of OTUs detected before filtering and are listed in **Supplemental data file 3**. Qiime2 was then used for diversity and compositional analyses of filtered, unrarefied reads. Unless indicated by “other”, all mapped OTUs are shown. For defined consortia, full length 16S rRNA sequencing was mapped to isolate whole genomes using minimap2 (v2.31)^98^. The best match reads were retained, with secondary or supplementary alignments excluded.

### Whole genome sequencing and probiotic property assessment

Isolates were grown in bacteriological media for two days, then washed and resuspended in DNA/RNA Shield (Zymo Research R1100-50). Hybrid whole genome sequencing was performed at Plasmidsaurus (Louisville, KY, USA) according to their standard pipeline. Briefly, long-read sequencing libraries were constructed using v14 library prep (Nanopore), then sequenced using a primer-free protocol on R10.4.1 flow cells. Base calling was performed using Dorado (v4.3), then quality filtering removed reads <300bp using Filtlong (v0.2.1). Whole genomes were assembled using Autocycler and annotated with Bakta (v1.11). Illumina paired-end short reads were used to polish the assembled genome readings. Short reads were processed using fastp with quality filtering (Phred ≥15, length ≥50bp, adapter trimming, poly-G trimming), aligned to long-read assembled genomes using bwa-mem2, and polished with Polypolish (v0.6.0). Whole genomes were assessed for probiotic properties by identifying annotations related to immunomodulation (expolysaccharide, S-layer protein, lipoteichoic acid, pilus assembly), adhesion (S-layer protein, fibronectin binding protein, mucin binding protein, laminin binding protein, pilus assembly, adhesin), peroxide production (superoxide dismutase, pyruvate oxidase, NADH oxidase, flavin reductase), and quorum sensing (lactacin F inducer). RiPPs were identified by identifying annotations (bacteriocin) or through antiSMASH 8.0^55^. NRPS and PKS were identified via antiSMASH 8.0^55^.

### Minibioreactor arrays

MBRAs were assembled as previously described^41^. One day prior to experiments, assembled MBRAs and SVF+ were placed in a micro-oxic chamber (1% oxygen, 5% carbon dioxide) to equilibrate overnight. The next day, reactors were filled with SVF+, then inoculated with 300 µL culture. This was considered day zero of each experiment. Reactors stabilized for 24 hours without media exchange, then flow was initiated at a rate of 0.9375 mL/hour, equivalent to 1.5 media turnovers per day. One milliliter of bioreactor volume was collected as early as day 2 or as late as day 7. For modified natural community experiments, natural communities or UTI89 were cultivated under micro-oxic conditions (1% oxygen) in SVF+ overnight, then washed and resuspended in SVF+ prior to inoculation into MBRAs. For defined microbial community experiments, DCs were assembled by combining cultured individual isolates in bacteriological media at a 1:1:1 ratio and stored in 20% glycerol at −80°C until use. 300 µL of glycerol stock were thawed, washed and resuspended in SVF+, then inoculated into MBRAs. For all modified natural community and isolate experiments, communities or isolates were infected on day 4 with 10^7^ CFU UTI89 Strep^R^. In DC infection experiments, communities were infected on with 10^7^ CFU UTI89 Strep^R^ on day 4 and day 5. For pathogen displacement experiments, UTI89 Strep^R^ was inoculated first, then reactors were treated with 10^9^ CFU of DCs on day 4. For all experiments, samples were serially diluted on plated on LB agar with 500 µg/mL streptomycin and CHROMagar Orientation to quantify CFU.

### Mice handling and vaginal colonization

Female C57BL/6J mice were bred and maintained at Baylor College of Medicine (BCM). Groups were assigned randomly and housed 4 mice per cage. Mice ate and drank ad libitum with a 12-hour light cycle. Female mice aged 6-12 weeks were estrous synced 24 hours prior to bacterial inoculation by administering 100 µL β-estradiol (Sigma-Aldrich) in sesame oil at 5 mg/mL via intraperitoneal injection. The next day, each animal was vaginally inoculated with 10^7^ CFU UTI89 Strep^R^ as previously described^85^. This was considered day 0. On days 1 through 7, vaginal swabs were collected as previously described^85^, then mice were vaginally inoculated with 1×10^9^ CFU vaginal community washed and resuspended in sterile PBS (VWR 21-040-CV). On day 7, mice were euthanized and reproductive tract tissues were dissected and homogenized in tubes containing sterile PBS and 1.0-mm-diameter zirconia/silica beads (Biospec Products; catalog number 11079110z) using a MagNA Lyser instrument (Roche Diagnostics). Vaginal swabs and homogenized tissues were serially diluted and plated on LB agar augmented with 500 ug/mL streptomycin to enumerate CFUs. Vaginal swabs from day 2 of treatment were assessed for MIP-2 (R&D Systems DY452) according to manufacturer instructions. Samples were diluted 1:5 in sample diluent (PBS with 0.1% bovine serum albumin) prior to analysis.

### Statistical analyses

All experiments were completed in at least duplicate unless otherwise indicated with results combined prior to analyses. Experimental sample size (n) and exact tests used are indicated in figure legends. Murine bacterial burdens, cytokine, and MBRA data were assessed by Mann-Whitney or Kruskal-Wallis tests when comparing two or three groups, respectively. Leiden clustering and Wilcoxon matched-pairs signed rank test were applied to single cell RNA sequencing. Uniform manifold approximation and projection (UMAP), principal component analysis (PCA), and principal coordinate analysis (PCoA) were used to visualize transcriptomics, 16s rRNA sequencing, and isolate functional characterization. Friedman test with Dunn’s correction for multiple comparisons was used for organoid bacterial burdens, LDH, and cytokines when comparing two or three groups, respectively. One sample T test against a theoretical mean of 100% was used for coculture assays. Two-way ANOVA with Benjamini, Krieger and Yekutieli correction and false discovery rate set at 5% was employed for fluorescent intensity, TEER, taxa relative abundance. Simple linear regression was used to assess correlation between lactic acid production and isolate activity or DC isolate and UPEC abundance in MBRAs. Taxa presence and abundance relative to UPEC clearance was assessed using generalized linear mixed effects model. 16S rRNA sequencing was assessed using Shannon alpha diversity, observed OTUs, Bray-Curtis distance, and one-way ANOVA for variance across PCoA1. Murine UPEC vaginal clearance was analyzed via log-rank Mantel-Cox test. Differential gene expression was determined using a generalized linear model where a log2-fold change>1.5 and an adjusted P value <0.05 were considered differentially expressed. Pathway analysis was performed using fGSEA with a gene set minimum of 15 and maximum of 500 and 10,000 permutations using the Reactome or Hallmark collection from Molecular Signature Databases. Statistical analyses were performed using GraphPad Prism v11.0.0.

## Ethics statement

All animal protocols and procedures were approved by the BCM Institutional Animal Care and Use Committee under protocol AN-8233. For human participants research, written informed consent was obtained under ethical approval of the Institutional Review Boards for Baylor College of Medicine (protocols H-47537, H-48947, and H-46887) or the University of Pennsylvania Hospital and Mount Sinai Hospital (protocols 842850 and 22–01728)

## Acknowledgements

We are grateful to all human participants involved in this study as well as Drs. Olubunmi Oladunjoye and Sobia Khan for their clinical assistance. We thank Drs. Mira Jeong and Tori Poplaski for helpful discussions for developing single cell RNA sequencing methodology. Single cell RNA library prep was carried out by Single Cell Genomics Core at Baylor College of Medicine, which is supported by NIH Shared Instrument Grants (P30CA125123, S10OD032189), and CPRIT grant RP200504. Library sequencing was performed by the Genomic and RNA Profiling Core at Baylor College of Medicine with funding from the NIH S10 grant (1S10OD036427). We thank members of the Baylor College of Medicine (BCM) 3D Organoid Core, with work supported by NIH U19 grant AI157981. We thank members of the Integrated Microscopy Core at BCM which is supported by the Center for Advanced Microscopy and Image Informatics (CAMII) with funding from NIH (DK56338, CA125123, ES030285) and CPRIT (RP150578, RP170719). We thank members of the BCM Single Cell Genomics Core, which is supported by NIH Shared Instrument Grants (P30CA125123, S10OD032189), and CPRIT grant RP200504. We thank members of the BCM Human Tissue Acquisition and Pathology Core, which is supported by P30 Cancer Center Support Grant (NCI-CA125123), for histology services. We are grateful for the generous donation of microbial isolates from Dr. David Corry (*C. albicans* CLCA10), Dr. Ammar Zafar (*K. pneumoniae* KPPR1), and Dr. Lauren Colbert (*L. iners* 185). We thank Dr. Barbara Trautner for leading the study collecting clinical urinary isolates (*E. coli* VAU051) and Dr. Michal Elovitz for leading the studies collecting human vaginal swab transcriptomics data.

## Author contributions

Conceptualization: SO, KAP; Data curation: SO, CMR; Formal analysis: SO, CMR; Funding acquisition: KAP, RAB, SEB; Investigation: SO, CMR, ART, AK, ABL, JJZ, HB, MLC, CS, ZAH, BJ, LAG, IC, SG; Methodology: SO, CMR, ART, AK, RAB, SEB; Resources: JR, RAB, SEB, KAP; Visualization: SO, CMR; Roles/Writing - original draft: SO, KAP; and Writing - review & editing: all authors.

## REFERENCES

1 He, Y. et al. Epidemiological trends and predictions of urinary tract infections in the global burden of disease study 2021. Sci Rep 15, 4702 (2025). 10.1038/s41598-025-89240-5

2 Foxman, B. Urinary tract infection syndromes: occurrence, recurrence, bacteriology, risk factors, and disease burden. Infect Dis Clin North Am 28, 1–13 (2014). 10.1016/j.idc.2013.09.003

3 Kikuchi, J. Y., Banaag, A. & Koehlmoos, T. P. Antibiotic Prescribing Patterns and Guideline Concordance for Uncomplicated Urinary Tract Infections Among Adult Women in the US Military Health System. JAMA Netw Open 5, e2225730 (2022). 10.1001/jamanetworkopen.2022.25730

4 Kot, B. Antibiotic Resistance Among Uropathogenic Escherichia coli. Pol J Microbiol 68, 403–415 (2019). 10.33073/pjm-2019-048

5 Advani, S. D. et al. State-of-the-Art Review: Recurrent Uncomplicated Urinary Tract Infections in Women. Clin Infect Dis 80, e31–e42 (2025). 10.1093/cid/ciae653

6 Boutouchent, N., Vu, T. N. A., Landraud, L. & Kennedy, S. P. Urogenital colonization and pathogenicity of E. Coli in the vaginal microbiota during pregnancy. Sci Rep 14, 25523 (2024). 10.1038/s41598-024-76438-2

7 Gupta, K. et al. Inverse association of H2O2-producing lactobacilli and vaginal Escherichia coli colonization in women with recurrent urinary tract infections. J Infect Dis 178, 446–450 (1998). 10.1086/515635

8 Brannon, J. R. et al. Invasion of vaginal epithelial cells by uropathogenic Escherichia coli. Nat Commun 11, 2803 (2020). 10.1038/s41467-020-16627-5

9 Whang, S. N. et al. Large-scale metagenomic characterization of the vaginal microbiome and uropathogens in women with recent bacterial vaginosis and urinary tract infections. Nat Commun 17 (2026). 10.1038/s41467-026-78217-1

10 Sekito, T. et al. Homology of Escherichia coli isolated from urine and vagina and their antimicrobial susceptibility in postmenopausal women with recurrent cystitis. J Infect Chemother 30, 1081–1084 (2024). 10.1016/j.jiac.2024.05.015

11 Navas-Nacher, E. L. et al. Relatedness of Escherichia coli colonizing women longitudinally. Mol Urol 5, 31–36 (2001). 10.1089/109153601750124285

12 Sharami, S. H., Afrakhteh, M. & Shakiba, M. Urinary tract infections in pregnant women with bacterial vaginosis. J Obstet Gynaecol 27, 252–254 (2007). 10.1080/01443610701194846

13 Harmanli, O. H., Cheng, G. Y., Nyirjesy, P., Chatwani, A. & Gaughan, J. P. Urinary tract infections in women with bacterial vaginosis. Obstet Gynecol 95, 710–712 (2000). 10.1016/s0029-7844(99)00632-8

14 Occhino, J. A., Byrnes, J. N., Wu, P. Y., Chen, J. & Walther-Antonio, M. R. Preoperative vaginal microbiome as a predictor of postoperative urinary tract infection. Sci Rep 14, 28990 (2024). 10.1038/s41598-024-78809-1

15 Percival-Smith, R., Bartlett, K. H. & Chow, A. W. Vaginal colonization of Escherichia coli and its relation to contraceptive methods. Contraception 27, 497–504 (1983). 10.1016/0010-7824(83)90046-x

16 Chow, A. W., Percival-Smith, R., Bartlett, K. H., Goldring, A. M. & Morrison, B. J. Vaginal colonization with Escherichia coli in healthy women. Determination of relative risks by quantitative culture and multivariate statistical analysis. Am J Obstet Gynecol 154, 120–126 (1986). 10.1016/0002-9378(86)90406-0

17 Grin, P. M., Kowalewska, P. M., Alhazzan, W. & Fox-Robichaud, A. E. Lactobacillus for preventing recurrent urinary tract infections in women: meta-analysis. Can J Urol 20, 6607–6614 (2013).

18 Sadahira, T. et al. Efficacy of Lactobacillus vaginal suppositories for the prevention of recurrent cystitis: A phase II clinical trial. Int J Urol 28, 1026–1031 (2021). 10.1111/iju.14636

19 Shoureshi, P. S., Niino, C. & Eilber, K. S. Can vaginal lactobacillus suppositories help reduce urinary tract infections? Int Urogynecol J 34, 2713–2718 (2023). 10.1007/s00192-023-05568-4

20 Gupta, V., Mastromarino, P. & Garg, R. Effectiveness of Prophylactic Oral and/or Vaginal Probiotic Supplementation in the Prevention of Recurrent Urinary Tract Infections: A Randomized, Double-Blind, Placebo-Controlled Trial. Clin Infect Dis 78, 1154–1161 (2024). 10.1093/cid/ciad766

21 Stapleton, A. E. et al. Randomized, placebo-controlled phase 2 trial of a Lactobacillus crispatus probiotic given intravaginally for prevention of recurrent urinary tract infection. Clin Infect Dis 52, 1212–1217 (2011). 10.1093/cid/cir183

22 Baerheim, A., Larsen, E. & Digranes, A. Vaginal application of lactobacilli in the prophylaxis of recurrent lower urinary tract infection in women. Scand J Prim Health Care 12, 239–243 (1994). 10.3109/02813439409029247

23 Beerepoot, M. A. et al. Lactobacilli vs antibiotics to prevent urinary tract infections: a randomized, double-blind, noninferiority trial in postmenopausal women. Arch Intern Med 172, 704–712 (2012). 10.1001/archinternmed.2012.777

24 Abdullatif, V. A. et al. Efficacy of Probiotics as Prophylaxis for Urinary Tract Infections in Premenopausal Women: A Systematic Review and Meta-Analysis. Cureus 13, e18843 (2021). 10.7759/cureus.18843

25 Kwok, L. et al. Adherence of Lactobacillus crispatus to vaginal epithelial cells from women with or without a history of recurrent urinary tract infection. J Urol 176, 2050–2054; discussion 2054 (2006). 10.1016/j.juro.2006.07.014

26 Atassi, F., Pho Viet Ahn, D. L. & Lievin-Le Moal, V. Diverse Expression of Antimicrobial Activities Against Bacterial Vaginosis and Urinary Tract Infection Pathogens by Cervicovaginal Microbiota Strains of Lactobacillus gasseri and Lactobacillus crispatus. Front Microbiol 10, 2900 (2019). 10.3389/fmicb.2019.02900

27 Bloom, S. M. et al. Vaginal microbiota impacts of a Lactobacillus crispatus live biotherapeutic and predictors of colonization in randomized controlled trial. Cell Host Microbe 34, 734–750 e710 (2026). 10.1016/j.chom.2026.03.003

28 Armstrong, E. et al. Vaginal Lactobacillus crispatus persistence following application of a live biotherapeutic product: colonization phenotypes and genital immune impact. Microbiome 12, 110 (2024). 10.1186/s40168-024-01828-7

29 Bloom, S. M. et al. Cysteine dependence of Lactobacillus iners is a potential therapeutic target for vaginal microbiota modulation. Nat Microbiol 7, 434–450 (2022). 10.1038/s41564-022-01070-7

30 Zhu, M. et al. Vaginal Lactobacillus fatty acid response mechanisms reveal a metabolite-targeted strategy for bacterial vaginosis treatment. Cell 187, 5413–5430 e5429 (2024). 10.1016/j.cell.2024.07.029

31 Antonio, M. A., Meyn, L. A., Murray, P. J., Busse, B. & Hillier, S. L. Vaginal colonization by probiotic Lactobacillus crispatus CTV-05 is decreased by sexual activity and endogenous Lactobacilli. J Infect Dis 199, 1506–1513 (2009). 10.1086/598686

32 Ottinger, S., Robertson, C. M., Branthoover, H. & Patras, K. A. The human vaginal microbiota: from clinical medicine to models to mechanisms. Curr Opin Microbiol 77, 102422 (2024). 10.1016/j.mib.2023.102422

33 Vander Donck, L., et al. Host-independent synergism between Lactobacillus crispatus and other vaginal lactobacilli. Cell Rep 44, 116171 (2025). 10.1016/j.celrep.2025.116171

34 Tsamir-Rimon, M. & Borenstein, E. A manifold-based framework for studying the dynamics of the vaginal microbiome. NPJ Biofilms Microbiomes 9, 102 (2023). 10.1038/s41522-023-00471-8

35 Kamiya, T. et al. Resource landscape shapes the composition and stability of the human vaginal microbiota. PLoS Biol 24, e3003575 (2026). 10.1371/journal.pbio.3003575

36 Ayehunie, S. et al. Development of an in vitro alternative assay method for vaginal irritation. Toxicology 279, 130–138 (2011). 10.1016/j.tox.2010.10.001

37 Mahajan, G. et al. Vaginal microbiome-host interactions modeled in a human vagina-on-a-chip. Microbiome 10, 201 (2022). 10.1186/s40168-022-01400-1

38 Zeng, B. et al. Sex hormone-responsive human vaginal epithelial organoids: a novel in vitro platform for studying Chlamydia trachomatis infection. Cell Commun Signal 24, 121 (2026). 10.1186/s12964-026-02685-7

39 Yu, X. et al. A protocol for vaginal wall-derived organoids from women with pelvic organ prolapse and benign controls: limited applicability to pathological uterosacral ligament tissues. Front Cell Dev Biol 14, 1977193 (2026). 10.3389/fcell.2026.1977193

40 Balough JL, S. K., Stransky TM, Chu T, Cameron AR, Babu SP, Gurung S, Rytel K, Gargett CE, Orwig, KE, Moalli PA. Epithelial stem cells in the premenopausal human vagina. bioRxiv (2026). 10.64898/2026.06.03.729864

41 Auchtung, J. M., Robinson, C. D., Farrell, K. & Britton, R. A. MiniBioReactor Arrays (MBRAs) as a Tool for Studying C. difficile Physiology in the Presence of a Complex Community. Methods Mol Biol 1476, 235–258 (2016). 10.1007/978-1-4939-6361-4_18

42 Sato, T. et al. Long-term expansion of epithelial organoids from human colon, adenoma, adenocarcinoma, and Barrett’s epithelium. Gastroenterology 141, 1762–1772 (2011). 10.1053/j.gastro.2011.07.050

43 Patton, D. L. et al. Epithelial cell layer thickness and immune cell populations in the normal human vagina at different stages of the menstrual cycle. Am J Obstet Gynecol 183, 967–973 (2000). 10.1067/mob.2000.108857

44 Ye, Z. et al. Molecular stratification of the human fetal vaginal epithelium by spatial transcriptome analysis. Acta Biochim Biophys Sin (Shanghai) 56, 1521–1536 (2024). 10.3724/abbs.2024063

45 Kaldhusdal, V. et al. The cervicovaginal microbiome associates with spatially restricted host transcriptional signatures throughout the human ectocervical epithelium and submucosa. PLoS Pathog 21, e1013677 (2025). 10.1371/journal.ppat.1013677

46 Shafaat, S., Mangir, N., Chapple, C., MacNeil, S. & Hearnden, V. A physiologically relevant, estradiol-17beta [E2]-responsive in vitro tissue-engineered model of the vaginal epithelium for vaginal tissue research. Neurourol Urodyn 41, 905–917 (2022). 10.1002/nau.24908

47 Consortium, G. T. The Genotype-Tissue Expression (GTEx) project. Nat Genet 45, 580–585 (2013). 10.1038/ng.2653

48 De Geest, K. et al. Growth and differentiation of human papillomavirus type 31b positive human cervical cell lines. Gynecol Oncol 49, 303–310 (1993). 10.1006/gyno.1993.1131

49 Fichorova, R. N., Rheinwald, J. G. & Anderson, D. J. Generation of papillomavirus-immortalized cell lines from normal human ectocervical, endocervical, and vaginal epithelium that maintain expression of tissue-specific differentiation proteins. Biol Reprod 57, 847–855 (1997). 10.1095/biolreprod57.4.847

50 Koch, H. et al. From “synthetic” to defined microbial communities for clearer terminology. Nat Commun 17 (2026). 10.1038/s41467-026-74251-1

51 France, M., Alizadeh, M., Brown, S., Ma, B. & Ravel, J. Towards a deeper understanding of the vaginal microbiota. Nat Microbiol 7, 367–378 (2022). 10.1038/s41564-022-01083-2

52 Kwon, M. S. & Lee, H. K. Host and Microbiome Interplay Shapes the Vaginal Microenvironment. Front Immunol 13, 919728 (2022). 10.3389/fimmu.2022.919728

53 Mahizan, N. A. et al. Terpene Derivatives as a Potential Agent against Antimicrobial Resistance (AMR) Pathogens. Molecules 24 (2019). 10.3390/molecules24142631

54 Segers, M. E. & Lebeer, S. Towards a better understanding of Lactobacillus rhamnosus GG--host interactions. Microb Cell Fact 13 Suppl 1, S7 (2014). 10.1186/1475-2859-13-S1-S7

55 Blin, K. et al. antiSMASH 8.0: extended gene cluster detection capabilities and analyses of chemistry, enzymology, and regulation. Nucleic Acids Res 53, W32–W38 (2025). 10.1093/nar/gkaf334

56 Dalmau, M., Maier, E., Mulet, N., Vinas, M. & Benz, R. Bacterial membrane injuries induced by lactacin F and nisin. Int Microbiol 5, 73–80 (2002). 10.1007/s10123-002-0063-2

57 Flores-Mireles, A. L., Walker, J. N., Caparon, M. & Hultgren, S. J. Urinary tract infections: epidemiology, mechanisms of infection and treatment options. Nat Rev Microbiol 13, 269–284 (2015). 10.1038/nrmicro3432

58 Nair, V. G. et al. Synergistic antipersister, efflux inhibitory & antibiofilm activities of vaginal Lactobacillus-derived postbiotics against UPEC: toward a novel therapeutic for utis. Sci Rep 16, 5005 (2026). 10.1038/s41598-026-35736-7

59 Song, C. H. et al. Lactobacillus crispatus Limits Bladder Uropathogenic E. coli Infection by Triggering a Host Type I Interferon Response. Proc Natl Acad Sci U S A 119, e2117904119 (2022). 10.1073/pnas.2117904119

60 Leccese Terraf, M. C., et al. In vitro effect of vaginal lactobacilli on the growth and adhesion abilities of uropathogenic Escherichia coli. Arch Microbiol 199, 767–774 (2017). 10.1007/s00203-016-1336-z

61 Hudson, P. L., Hung, K. J., Bergerat, A. & Mitchell, C. Effect of Vaginal Lactobacillus Species on Escherichia coli Growth. Female Pelvic Med Reconstr Surg 26, 146–151 (2020). 10.1097/SPV.0000000000000827

62 Wei, X. et al. Vaginal microbiomes show ethnic evolutionary dynamics and positive selection of Lactobacillus adhesins driven by a long-term niche-specific process. Cell Rep 43, 114078 (2024). 10.1016/j.celrep.2024.114078

63 Lacroix, G., Gouyer, V., Gottrand, F. & Desseyn, J. L. The Cervicovaginal Mucus Barrier. Int J Mol Sci 21 (2020). 10.3390/ijms21218266

64 Moraitis, I. et al. Mucosal Macrophages Govern Intestinal Regeneration in Response to Injury. Gastroenterology 169, 119–135 e126 (2025). 10.1053/j.gastro.2025.01.252

65 Ulibarri, M. R. et al. Epithelial organoid supports resident memory CD8 T cell differentiation. Cell Rep 43, 114621 (2024). 10.1016/j.celrep.2024.114621

66 Zhuang, B. M. et al. Single-cell characterization of self-renewing primary trophoblast organoids as modeling of EVT differentiation and interactions with decidual natural killer cells. BMC Genomics 24, 618 (2023). 10.1186/s12864-023-09690-x

67 Pan, M., Hidalgo-Cantabrana, C., Goh, Y. J., Sanozky-Dawes, R. & Barrangou, R. Comparative Analysis of Lactobacillus gasseri and Lactobacillus crispatus Isolated From Human Urogenital and Gastrointestinal Tracts. Front Microbiol 10, 3146 (2019). 10.3389/fmicb.2019.03146

68 Ravel, J. et al. Vaginal microbiome of reproductive-age women. Proc Natl Acad Sci U S A 108 Suppl 1, 4680–4687 (2011). 10.1073/pnas.1002611107

69 Amerson-Brown, M. H. et al. Cultivated Human Vaginal Microbiome Communities Impact Zika and Herpes Simplex Virus Replication in ex vivo Vaginal Mucosal Cultures. Front Microbiol 9, 3340 (2018). 10.3389/fmicb.2018.03340

70 Petrova, M. I., Reid, G., Vaneechoutte, M. & Lebeer, S. Lactobacillus iners: Friend or Foe? Trends Microbiol 25, 182–191 (2017). 10.1016/j.tim.2016.11.007

71 Jackman, C. M., Deans, K. W., Forney, L. J. & Lin, X. N. Microdroplet co-cultivation and interaction characterization of human vaginal bacteria. Integr Biol (Camb) 11, 69–78 (2019). 10.1093/intbio/zyz006

72 Johnston, W. et al. In vitro bacterial vaginosis biofilm community manipulation using endolysin therapy. Biofilm 5, 100101 (2023). 10.1016/j.bioflm.2022.100101

73 Nelson, K. M. et al. A microphysiologic human cervical model recapitulates microbial, immune, and pathogenic properties of sexually transmitted infections. Sci Adv 12, eaeb4864 (2026). 10.1126/sciadv.aeb4864

74 Qin, L. et al. Population-level analyses identify host and environmental variables influencing the vaginal microbiome. Signal Transduct Target Ther 10, 64 (2025). 10.1038/s41392-025-02152-8

75 Bradford, L. L. & Ravel, J. The vaginal mycobiome: A contemporary perspective on fungi in women’s health and diseases. Virulence 8, 342–351 (2017). 10.1080/21505594.2016.1237332

76 Baradwan, S. et al. Vaginal probiotics as an adjunct to antibiotic prophylaxis in the management of preterm premature rupture of membranes: A systematic review and meta-analysis of randomized controlled trials. Eur J Obstet Gynecol Reprod Biol 291, 112–119 (2023). 10.1016/j.ejogrb.2023.10.011

77 Bhosale, V. B., Koparde, A. A. & Thorat, V. M. Vulvovaginal candidiasis-an overview of current trends and the latest treatment strategies. Microb Pathog 200, 107359 (2025). 10.1016/j.micpath.2025.107359

78 Maleki-Hajiagha, A., Karimi, R., Abbasi, S., Emami, N. & Amidi, F. Vaginal probiotics as therapeutic adjuncts for improving embryo transfer success rates: a systematic review and meta-analysis. BMC Pregnancy Childbirth 25, 262 (2025). 10.1186/s12884-025-07338-0

79 Abou Chacra, L., Fenollar, F. & Diop, K. Bacterial Vaginosis: What Do We Currently Know? Front Cell Infect Microbiol 11, 672429 (2021). 10.3389/fcimb.2021.672429

80 Potloane, D. et al. VIBRANT: A phase 1 randomized trial of multi-strain vaginal L. crispatus live biotherapeutic products in people with bacterial vaginosis. Cell Host Microbe 34, 751–760 e755 (2026). 10.1016/j.chom.2026.02.016

81 Ravel, J. et al. Impact of a multi-strain L. crispatus-based vaginal synbiotic on the vaginal microbiome: a randomized placebo-controlled trial. NPJ Biofilms Microbiomes 11, 158 (2025). 10.1038/s41522-025-00788-6

82 Djukovic, A. et al. Lactobacillus supports Clostridiales to restrict gut colonization by multidrug-resistant Enterobacteriaceae. Nat Commun 13, 5617 (2022). 10.1038/s41467-022-33313-w

83 Lev-Sagie, A. et al. Vaginal microbiome transplantation in women with intractable bacterial vaginosis. Nat Med 25, 1500–1504 (2019). 10.1038/s41591-019-0600-6

84 Hussain, F. A. et al. Donation strain engraftment demonstrates feasibility of vaginal microbiota transplantation to prevent recurrent bacterial vaginosis. medRxiv (2025). 10.1101/2025.08.27.25334544

85 Mejia, M. E. et al. Vaginal microbial dynamics and pathogen colonization in a humanized microbiota mouse model. NPJ Biofilms Microbiomes 9, 87 (2023). 10.1038/s41522-023-00454-9

86 Hemmerling, A., Wierzbicki, M. R., Armstrong, E. & Cohen, C. R. Response to Antibiotic Treatment of Bacterial Vaginosis Predicts the Effectiveness of LACTIN-V (Lactobacillus crispatus CTV-05) in the Prevention of Recurrent Disease. Sex Transm Dis 51, 437–440 (2024). 10.1097/OLQ.0000000000001962

87 Mulvey, M. A., Schilling, J. D. & Hultgren, S. J. Establishment of a persistent Escherichia coli reservoir during the acute phase of a bladder infection. Infect Immun 69, 4572–4579 (2001). 10.1128/IAI.69.7.4572-4579.2001

88 Mobley, H. L. et al. Pyelonephritogenic Escherichia coli and killing of cultured human renal proximal tubular epithelial cells: role of hemolysin in some strains. Infect Immun 58, 1281–1289 (1990). 10.1128/iai.58.5.1281-1289.1990

89 Mauk, K. E. et al. Commensal colonization of Candida albicans in the mouse gastrointestinal tract is mediated via expression of candidalysin and adhesins. Microbiol Spectr 13, e0056725 (2025). 10.1128/spectrum.00567-25

90 Lohmussaar, K. et al. Patient-derived organoids model cervical tissue dynamics and viral oncogenesis in cervical cancer. Cell Stem Cell 28, 1380–1396 e1386 (2021). 10.1016/j.stem.2021.03.012

91 Brandt, K. & Barrangou, R. Adaptive response to iterative passages of five Lactobacillus species in simulated vaginal fluid. BMC Microbiol 20, 339 (2020). 10.1186/s12866-020-02027-8

92 Chen, S., Zhou, Y., Chen, Y. & Gu, J. fastp: an ultra-fast all-in-one FASTQ preprocessor. Bioinformatics 34, i884–i890 (2018). 10.1093/bioinformatics/bty560

93 Kopylova, E., Noé, L. & Touzet, H. SortMeRNA: fast and accurate filtering of ribosomal RNAs in metatranscriptomic data. Bioinformatics 28, 3211–3217 (2012). 10.1093/bioinformatics/bts611

94 Kim, D., Langmead, B. & Salzberg, S. L. HISAT: a fast spliced aligner with low memory requirements. Nat. Methods 12, 357–360 (2015). 10.1038/nmeth.3317

95 Liao, Y., Smyth, G. K. & Shi, W. featureCounts: an efficient general purpose program for assigning sequence reads to genomic features. Bioinformatics 30, 923–930 (2014). 10.1093/bioinformatics/btt656

96 Hummel, M., Hudson, J. B. & Laimins, L. A. Differentiation-induced and constitutive transcription of human papillomavirus type 31b in cell lines containing viral episomes. J. Virol. 66, 6070–6080 (1992). 10.1128/jvi.66.10.6070-6080.1992

97 Edwards, V. L. et al. Three-dimensional models of the cervicovaginal epithelia to study host-microbiome interactions and sexually transmitted infections. Pathog Dis 80 (2022). 10.1093/femspd/ftac026

98 Li, H. Minimap2: pairwise alignment for nucleotide sequences. Bioinformatics 34, 3094–3100 (2018). 10.1093/bioinformatics/bty191

