## Supplemental Table 1, Supplemental Figures 1-5, Supplemental data file captions for "Human vaginal epithelial organoids for biotherapeutic development against uropathogens"

**Contents:**

Supplemental Table 1

Supplemental Figures 1-5

Legends for Supplemental data files 1-3

**Supplemental Table 1. Patient demographics from five organoid donor lines.**

| **VEO ID** | **Age** | **Race/Ethnicity** | **Days since start**  **of last period** |
| --- | --- | --- | --- |
| 801 | 35 | white | 2 |
| 802 | 24 | white | 2 |
| 803 | 26 | white | 2 |
| 806 | 28 | Hispanic/latino | 2 |
| 807 | 25 | Hispanic/latino | 2 |

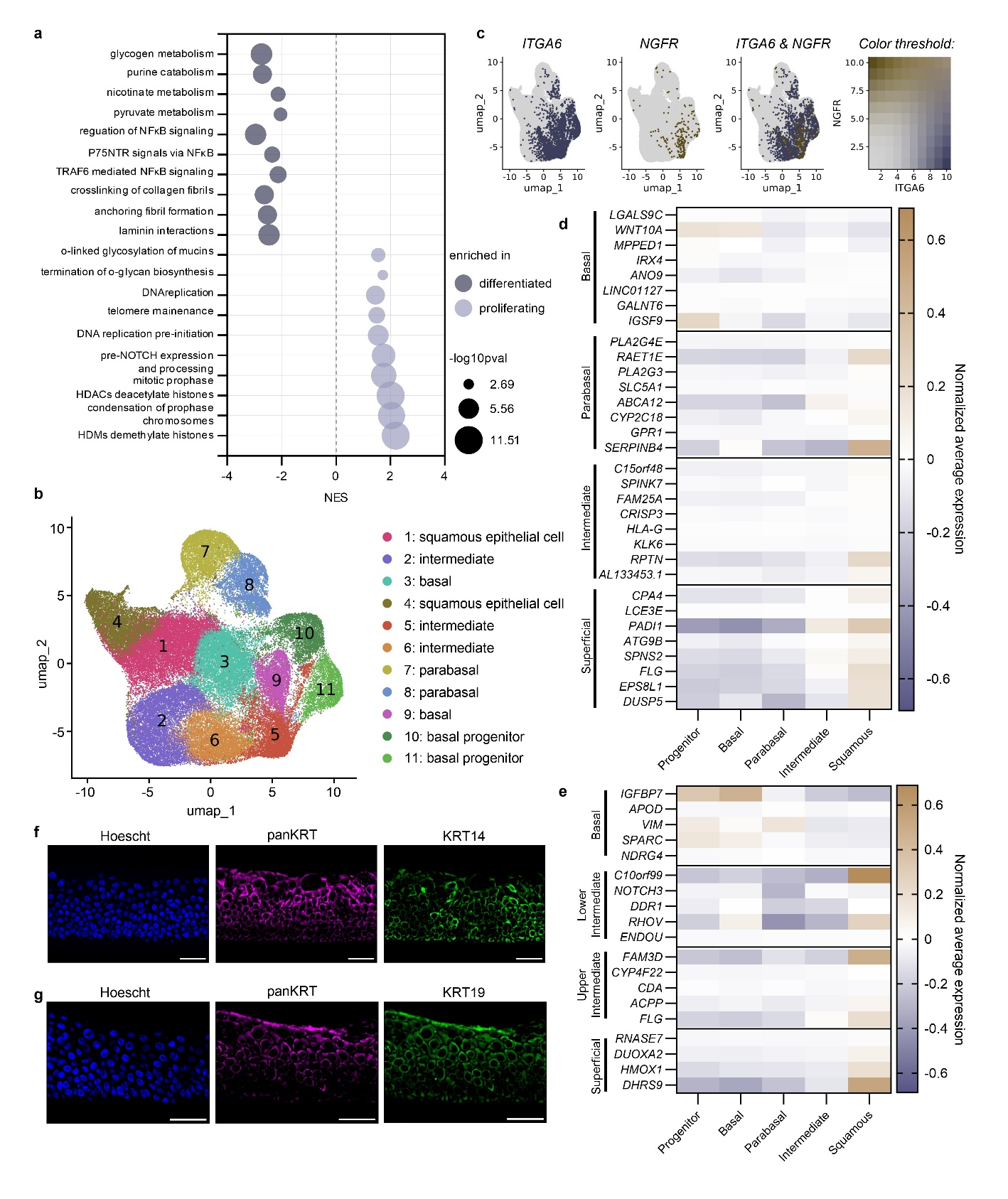

**Supplemental figure 1**. **VEOs are a novel model of the vaginal epithelium.** (**a**) Select Reactome pathway analysis of proliferating 3-dimensional (3D) VEOs (donors 802, 803, 806) and differentiated VEOs (donors 802, 803, 806, 807) on transwells. Data were analyzed by fGSEA with a gene set minimum of 15 and maximum of 500 and 10,000 permutations using the Reactome collection from Molecular Signature Databases. (**b**) UMAP depicting 12 unique cell populations identified via Leiden clustering. (**c**) UMAPs depicting *ITGA6* and *NGFR* expressing cells as well as a double positive population. Heatmap of transcript expression across VEO donor 802 cell types of genes identified in spatially distinct regions of human fetal (**d**) and adult (**e**) vaginal tissue. (**f,g**) IF microscopy of VEO donor 802 depicting nuclei (blue), KRT14 (green, **f**), KRT19 (green, **g**) and pan-KRT (magenta). Scale bars represent 40µm.

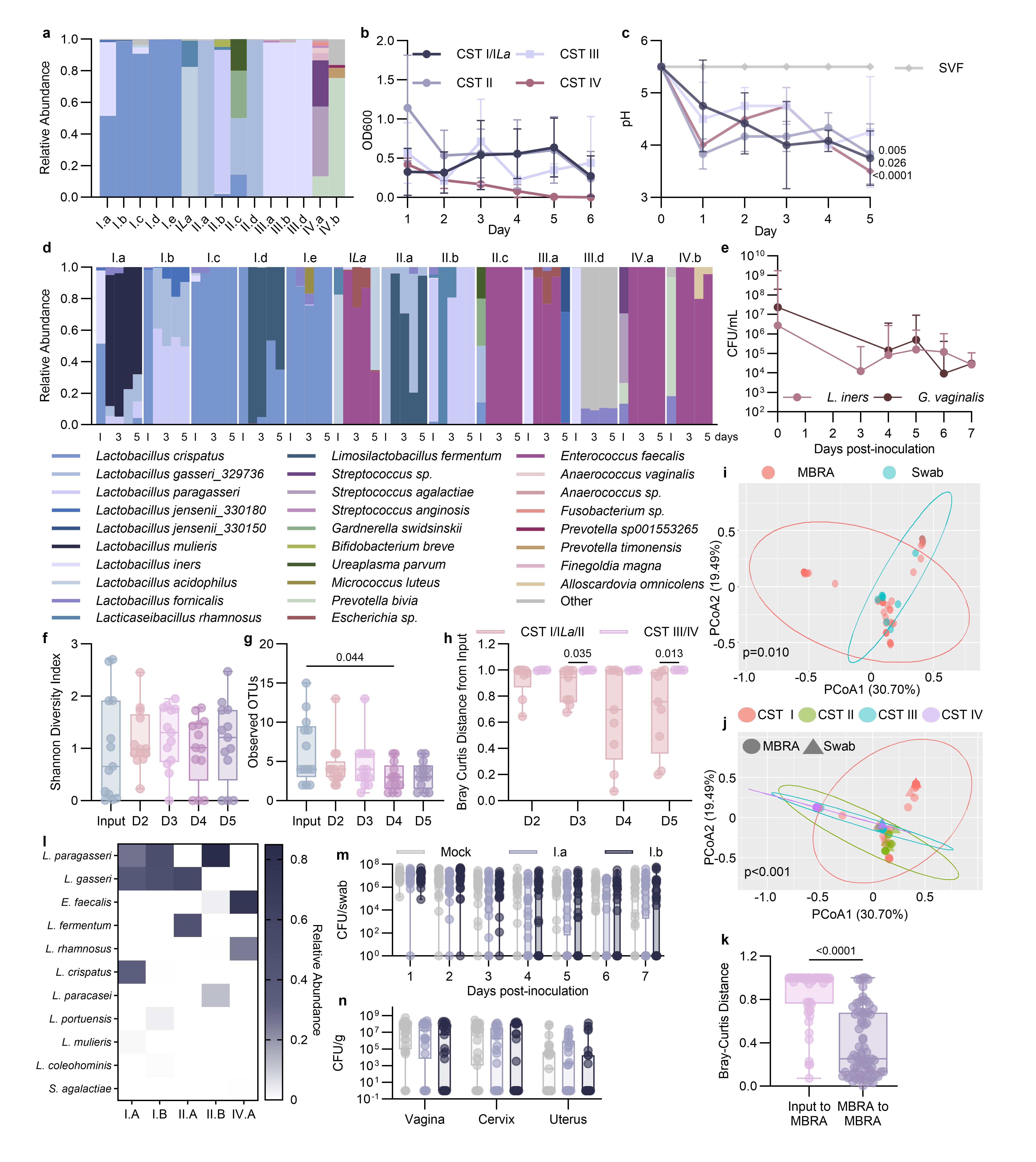

**Supplemental figure 2**. **MBRAs model CST I and CST II vaginal communities.** (**a**) Long-read 16S rRNA profiling of vaginal swabs. Average OD600 (**b**) and pH (**c**) of vaginal communities cultivated in MBRAs. (**d**) Stacked bar plot depicting relative abundance of taxa identified by long-read 16S rRNA sequencing in vaginal swabs and MBRA cultivated vaginal communities. (**e**) *L. iners* 185 and *G. vaginalis* TPS_007.5 recovered from monoculture in MBRAs. Shannon alpha diversity (**f**), observed OTUs (**g**), and Bray-Curtis distance (**h**) for communities derived from vaginal swabs or cultivated in MBRAs. Principal coordinate analysis of 16S rRNA sequencing grouped by vaginal swabs and communities cultivated in MBRAs (**i**) or grouped by CST (**j**). (**k**) Bray-Curtis distance between swab (input) and MBRA samples and between MBRA samples across timepoints. (**l**) Taxa relative abundance of modified natural communities sampled immediately prior to infection with UPEC. UPEC CFU recovered from vaginal swabs (**m**) and reproductive tract tissues (**n**) from mice treated with modified natural communities. Box and whisker plots show median, all points, and extend from 25th to 75th percentiles. *n=*2-6 (b,c), *n=*3-5 (e), *n=*13 (f,g), *n=*4-9 (h), *n=*13-52 (i), *n=*10-30 (j), *n=*52-78 (k), *n=*3-4 (l), *n=*20-27 (m,n). Data were analyzed by two-way ANOVA with Benjamini, Krieger and Yekutieli correction (b,c) or Tukey’s correction for multiple comparisons (m,n), one-way ANOVA for variance across PCoA1 (i,j), Kruskal-Wallis test Dunn’s correction for multiple comparisons (f,g), or Mann-Whitney test (h,k).

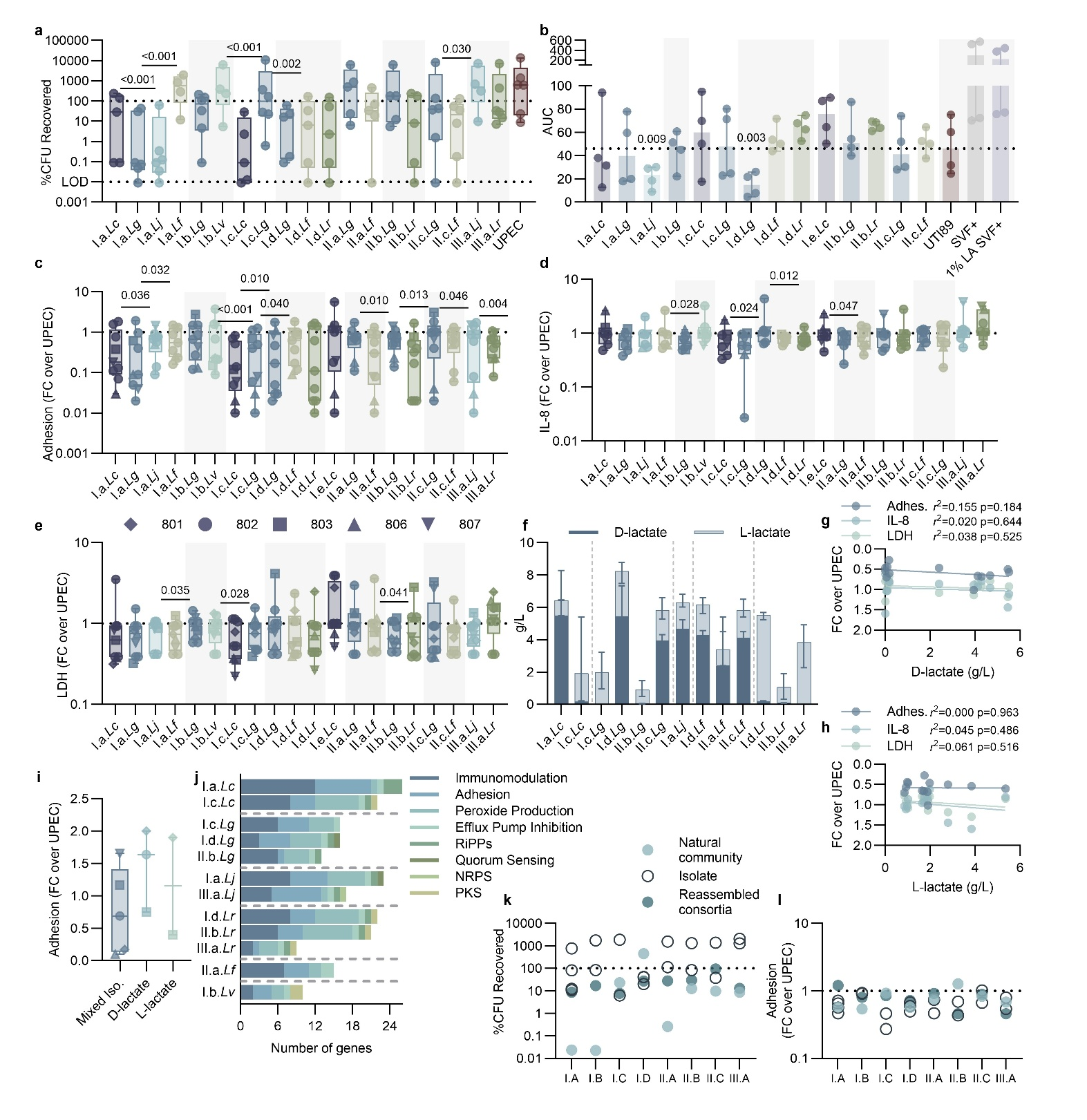

**Supplemental figure 3**. ***Lactobacillus* isolates modulate UPEC pathogenicity in VEOs.** (**a**) UPEC CFU recovered from batch coculture with *Lactobacillus* isolates. (**b**) Area under the growth curve (AUC) of UPEC grown in spent supernatant from isolates. Fold change in adhesions (**c**), apical IL-8 release (**d**), and LDH release (**e**) from VEOs pretreated with isolates then infected with UPEC. (**f**) Lactate production from isolates grown in SVF. Fold chance in adhesion, IL-8, and LDH from VEOs treated with isolates correlated with D-lactate (**g**) and l-lactate (**h**) production in SVF. (**i**) Fold change in UPEC adhesion to VEOs pretreated with lactic acid. (**j**) Number of genes related to host or microbial targeting properties identified in isolates by whole genome sequencing. Comparison of CFU recovered from batch coculture (**k**) or VEO adhesion (**l**) from modified natural communities, isolates, and reassembled isolate consortia. Box and whisker plots show median, all points, and extend from 25th to 75th percentiles. Data represent at least two independent experiments. Points are shaped by donor. *n=*4-6 (a), *n=*4 (b), *n=*1-3 replicates per donor for 5 donors (c-e), *n=*3 (f), *n=*13 (g,h), *n=*2-5 (i), *n=*2-4 isolates per community (k,l). Data were analyzed by one-sample T test against a theoretical value of 100 (a) or 1 (i), Kruskal-Wallis test with Dunn’s correction for multiple comparisons (b), Friedman Test with Dunn’s correction for multiple comparisons (c-e), simple linear regression (g,h).

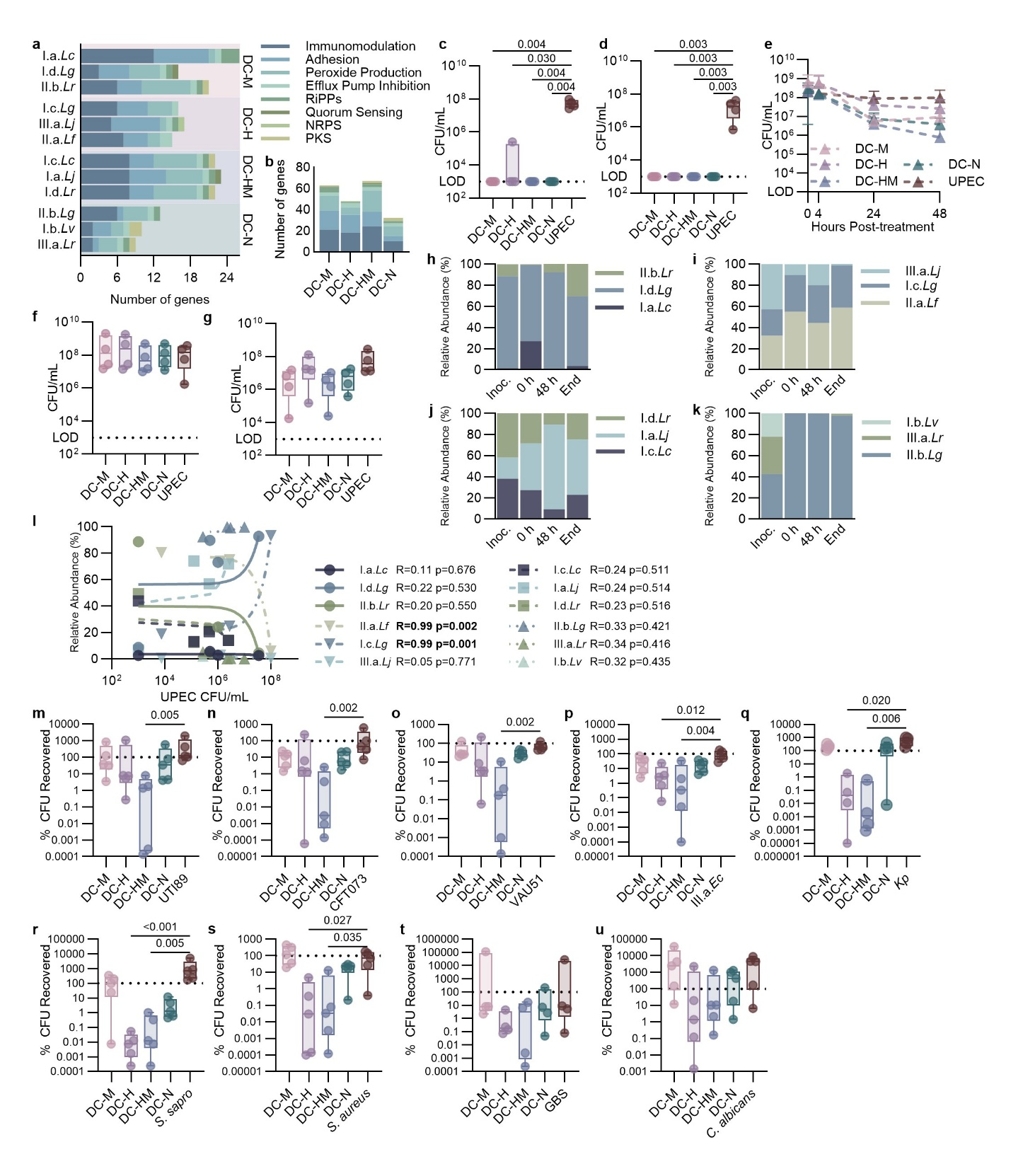

**Supplemental figure 4**. **Defined consortia have broad protective activity in microbe-based assays.** Number of genes related to host or microbial targeting properties identified in individual DC isolates (**a**) and DCs collectively (**b**) identified by whole genome sequencing. UPEC CFU recovered from infected DCs 24 hours post-first infection (**c**) and second infection (**d**). (**e**) UPEC CFU over time from MBRAs after addition of DCs. UPEC CFU recovered from infected DCs 4 hours (**f**) and 24 hours (**g**) post-treatment with DCs. Relative abundance of component isolates in DC input or from MBRAs pre- and 48 hours post-infection with UPEC or at the end of pathogen displacement experiments for DC-M (**h**), DC-H (**i**), DC-HM (**j**), or DC-N (**k**). (**l**) Correlation of relative abundance of isolates and pathogen displacement UPEC CFU 48 hours post-treatment in MBRAs. Proportion inoculum recovered from batch coculture of DCs with UTI89 (**m**), CFT073 (**n**), VAU051 (**o**), III.a.*Ec* (**p**), *K. pneumoniae* (**q**)*, S. saprophyticus* (**r**)*, S. aureus* (**s**)*,* GBS (**t**), and *C. albicans* (**u**). Box and whisker plots show median, all points, and extend from 25th to 75th percentiles. Data represent at least two independent experiments. Kp abbreviates *K. pneumoniae*, *S. sapro* abbreviates *S. saprophyticus*. *n=*4 (c-g,l,q,t), *n=*3-4 (h-k), *n=*5 (m-p,r,s,u). Data were analyzed by Kruskal-Wallis test with Dunn’s correction for multiple comparisons (c,d,f,g,m-u), two-way ANOVA with Benjamini, Krieger and Yekutieli correction and false discovery rate set at 5% (h-k), or simple linear regression (l).

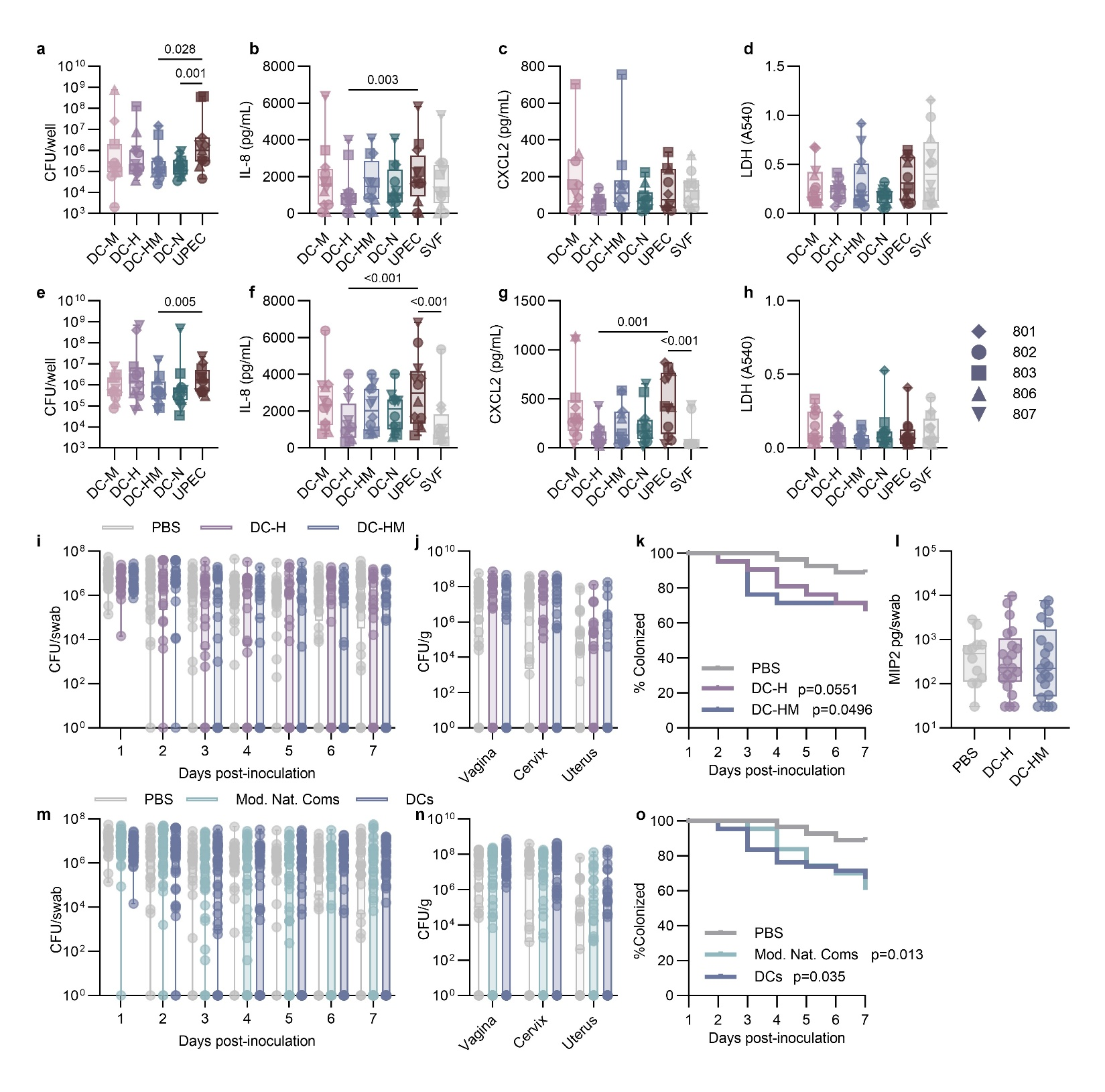

**Supplemental figure 5**. **Defined consortia modulate cytokine production in VEOs but not in mice.** UPEC CFU recovered (**a**) and apical IL-8 (**b**), CXCL2 (**c**), and LDH (**e**) released by VEOs treated with DCs prior to UPEC infection. CFU recovered (**e**) and apical IL-8 (**f**), CXCL2 (**g**), and LDH (**h**) released by VEOs treated with DCs after UPEC infection. UPEC CFU recovered from swabs (**i**) or tissues (**j**) from mice treated with DCs. (**k**) Vaginal UPEC clearance rate from mice treated with DCs. (**l**) MIP2 recovered from mouse vaginal swabs on day 2 of DC treatment. UPEC CFU recovered from swabs (**m**) or tissues (**n**) from mice treated with DCs or modified natural communities (same as in Figure 2m-n and S5i-j combined). (**o**) Vaginal UPEC clearance rate from mice treated with DCs or modified natural communities (same as in Figure 3l and S5k combined). Box and whisker plots show median, all points, and extend from 25th to 75th percentiles. Data represent at least two independent experiments. Points are shaped by donor. Data in panels m, n, and o represent data aggregated from Figures S2m and S5i, S2n and S5j, or 3l, respectively. *n=*2-3 replicates per donor across 5 donors (a-h), *n=*21-27 (i-k), *n=*12-21 (l), *n=*27-43 (m-o). Data were analyzed by Friedman Test with Dunn’s correction for multiple comparisons (a-h), two-way ANOVA with Benjamini, Krieger and Yekutieli correction and false discovery rate set at 5% (i,j,m,n), Mantel-Cox log-rank test (k,o), or Kruskal-Wallis test with Dunn’s correction for multiple comparisons (l).

**Supplemental data file 1. Single cell RNA sequencing cell type markers.** Differentially expressed genes in VEO donor line 802 single cell RNA sequencing cell subsets (basal progenitor, basal, parabasal, intermediate, and squamous). Data are supplemental to Figure 1.

**Supplemental data file 2. Pathway Analysis of VEOs exposed to vaginal microbes.** Significantly differentially expressed Reactome pathways in bulk RNA sequencing data of VEO donor lines 802, 803, 806, and 807 after exposure to vaginal microbes for 4 hours. Data are supplemental to Figure 2.

**Supplemental data file 3. Decontamination of 16S rRNA gene amplicon sequencing.** OTUs removed from long-read 16S rRNA gene amplicon sequencing during decontamination filtering.
